# Ubiquitination of non-muscle myosins restricts pre-ciliary vesicle transport to determine cilium size

**DOI:** 10.64898/2026.11.30.770122

**Authors:** Urbi Mukhopadhyay, Greta Ebnicher, Jonas Aufdermauer, Michael Adams, Sarah Gharbi, Koraljka Husnjak, Maria Boskovic, Hans-Martin Maischein, Carmen Büttner, Mandy Rettel, Frank Stein, Parviz Ghezellou, Bhavesh Parmar, Thorsten Mosler, Christian Münch, Ana J. Garcia-Saez, Didier Y R Stainier, Ivan Dikic, Sagar Bhogaraju

## Abstract

Organelle growth and size are precisely controlled by coordinated delivery and assembly of cellular cargo, yet how cells restrict cargo supply to prevent excessive organelle growth remains poorly understood. Here, we use primary cilia, dynamic signaling organelles, whose assembly and growth depend on the delivery of pre-ciliary vesicles, as a model for addressing this question. We identify ubiquitin-dependent regulation of non-muscle myosins, MYH9/10, as a conserved mechanism that actively controls pre-ciliary vesicle delivery to determine cilium size. UBE4B-mediated ubiquitination and turnover of MYH9/10 limits pre-ciliary vesicle transport to the ciliary base, thereby preventing excessive ciliary growth. Loss or acute degron mediated depletion of UBE4B nearly doubles the pre-ciliary vesicle accumulation at the ciliary base and produces cilia that are two- to threefold longer than normal. Depletion of MYH9/10 rescues the excessive ciliary growth caused by UBE4B loss, establishing UBE4B-MYH9/10 pathway as a critical regulator of cilium size. Overexpression of wild type, but not catalytically-inactive, UBE4B abolishes ciliogenesis. In zebrafish, *ube4b*-deficiency causes elongation of primary and motile cilia across multiple tissues, including nodal cilia, accompanied by ciliopathy-associated developmental abnormalities such as left-right patterning defects. Together, our findings identify ubiquitin-dependent regulation of trafficking motors as a conserved mechanism to actively regulate organelle size and development.

## Main

The mechanisms by which cells maintain organelles of defined size remain a fundamental question in cell biology^1–4^. Eukaryotic cilia/flagella provide a powerful model to study organelle size control because their size can be easily quantified by measuring cilium length, their assembly and disassembly can be monitored experimentally with well-defined kinetics^5^. Maintaining appropriate cilium size is critical for normal cellular physiology, and abnormal cilium length has been linked to human diseases including ciliopathies and several cancers^6,7^. Understanding how cells actively regulate cilium size is therefore of broad biological importance.

Eukaryotic cilia/flagella are evolutionarily conserved, microtubule-based organelles that function as cellular antennae and participates in cellular signalling, sensory reception and motility^8^. Ciliary assembly and maintenance rely upon constant bidirectional ferrying of ciliary building blocks between the cell body and the cilium by a multimolecular intraflagellar transport (IFT)-machinery^9^. IFT of ciliary components into the cilium (anterograde-IFT) is powered by kinesin-II motor during cilium assembly^10,11^, whereas, retrograde trafficking of turnover products using IFT-dynein (retrograde-IFT)^12–14^ promotes cilium disassembly. The length of a cilium is regulated mostly through the precise balance of anterograde and retrograde IFT among other factors^5^. Increased anterograde IFT trains are observed during assembly of the cilium, and their abundance/frequency gradually decreases until the cilium reaches a steady-state^15^. Cilium disassembly is accompanied by a further decrease in the occurrence of anterograde IFT trains^16^. Despite strong correlations between IFT frequency and ciliary assembly stage, a regulatory mechanism controlling ciliary length via IFT modulation remains unidentified. Consequently, whether ciliary size is governed by IFT regulation, an independent mechanism, or a combination of both remains unclear.

Before axoneme elongation begins, ciliogenesis requires the coordinated delivery of membrane and protein cargo in pre-ciliary vesicles to the mother centriole. Early events in the ciliary assembly were revealed in the 1960s by Sorokin S^17^ who through a series of meticulously acquired electron micrographs of the ciliary and centriolar regions proposed a ciliary vesicle trafficking system. According to this model, ciliogenesis begins with sequential docking and fusion of pre-ciliary vesicles at the distal end of the mother centriole, leading to formation of the ciliary sheath around the modified mother centriole (basal body). This process is accompanied by the extension of the basal body into the proximal ciliary axoneme. Fusing of the ciliary sheath with the plasma membrane allows the creation of ciliary membrane. This description of early ciliary assembly has largely stood the test of time and since then several key molecular players involved in this vesicle trafficking have been revealed. Trans-Golgi network and the recycling endosome derived vesicles marked by a small GTPase Rab11 and the guanine nucleotide exchange factor Rabin8 are trafficked to the mother centriole in a process regulated by the Bardet-Biedl syndrome (BBS) complex^18–21^. Rab11 activates the guanine nucleotide exchange activity of Rabin8 towards Rab8 which is another small GTPase that translocates to the base of the cilium at the early stages of ciliary assembly^19^. Membrane remodellers EHD1 and EHD3 aid in the fusion of pre-ciliary vesicles at the distal end of the mother centriole while the activated Rab8 assists in the extension of this vesicle into the ciliary sheath^22^. Although the evidence is indirect, it has also been proposed that cytoplasmic dynein II carries the pre-ciliary vesicles to the mother centriole while the actin-based motor myosin Va transports them from near the mother centriole to the distal appendages^23^. Despite these advances, no known molecular mechanism governing cilium size has been shown to alter either IFT frequency or precursor delivery to the ciliary base.

In this study, using human cells together with zebrafish models, we demonstrate that the ubiquitin ligase UBE4B is a novel regulator of pre-ciliary vesicle transport and cilium size. UBE4B ubiquitinates the non-muscle myosins MYH9/10 to limit pre-ciliary vesicle delivery to the ciliary base, thereby regulating cilium size. This ubiquitin-dependent mechanism of ciliary length regulation is conserved in both motile and non-motile cilia, from zebrafish to humans. Together, our findings provide a model in which the precise regulation of cargo-delivering motors plays a decisive role in controlling organelle size.

## Results

### UBE4B regulates cilium length and pre-ciliary vesicle trafficking

We hypothesized that potential regulatory factors actively controlling cilium size might transiently associate with the cilium at a defined ciliary assembly stage. In immortalized Retinal pigment epithelial (RPE-1) cells, it was previously shown that withdrawing serum leads to the assembly of the cilium while re-addition of serum leads to its disassembly^24^. We therefore performed an unbiased comparative ciliary proteomics analysis in which, using the K40 acetylated α tubulin antibody, we isolated axonemal fractions from RPE-1 cells with fully assembled steady state cilia (24h serum withdrawal) and also when cells disassemble cilia (6h serum re-addition) **(Figure 1A, B)**. Because proteins transiently enriched during cilium disassembly are likely to represent active regulators of ciliary remodeling rather than constitutive structural components, we focused on candidates selectively enriched under cilium disassembly. Functional annotation of the identified candidates showed involvement in ubiquitin-dependent proteostasis, golgi organization and vesicle trafficking, cytoskeletal organization, lipid metabolism, signalling and cell cycle (**Figure 1C**). Among these, UBE4B emerged as the only ubiquitin ligase enriched during cilium disassembly. Given that ubiquitin ligases provide rapid and reversible control of protein abundance and activity, UBE4B represented a compelling candidate regulator of cilium size and ciliary dynamics. UBE4B is a U-box domain containing ubiquitin ligase that has been shown to possess both E3 and E4 ligase activities^25^. Although UBE4B had been previously detected in ciliary proteomics datasets^26,27^ no ciliary-specific role has been assigned to UBE4B as yet. Consistent with our proteomics experiment, proximity ligation assay (PLA) confirmed increased association of UBE4B with acetylated tubulin during cilium resorption/disassembly compared to steady-state cilia **(Figure S1A, B)**.

**Figure 1:**
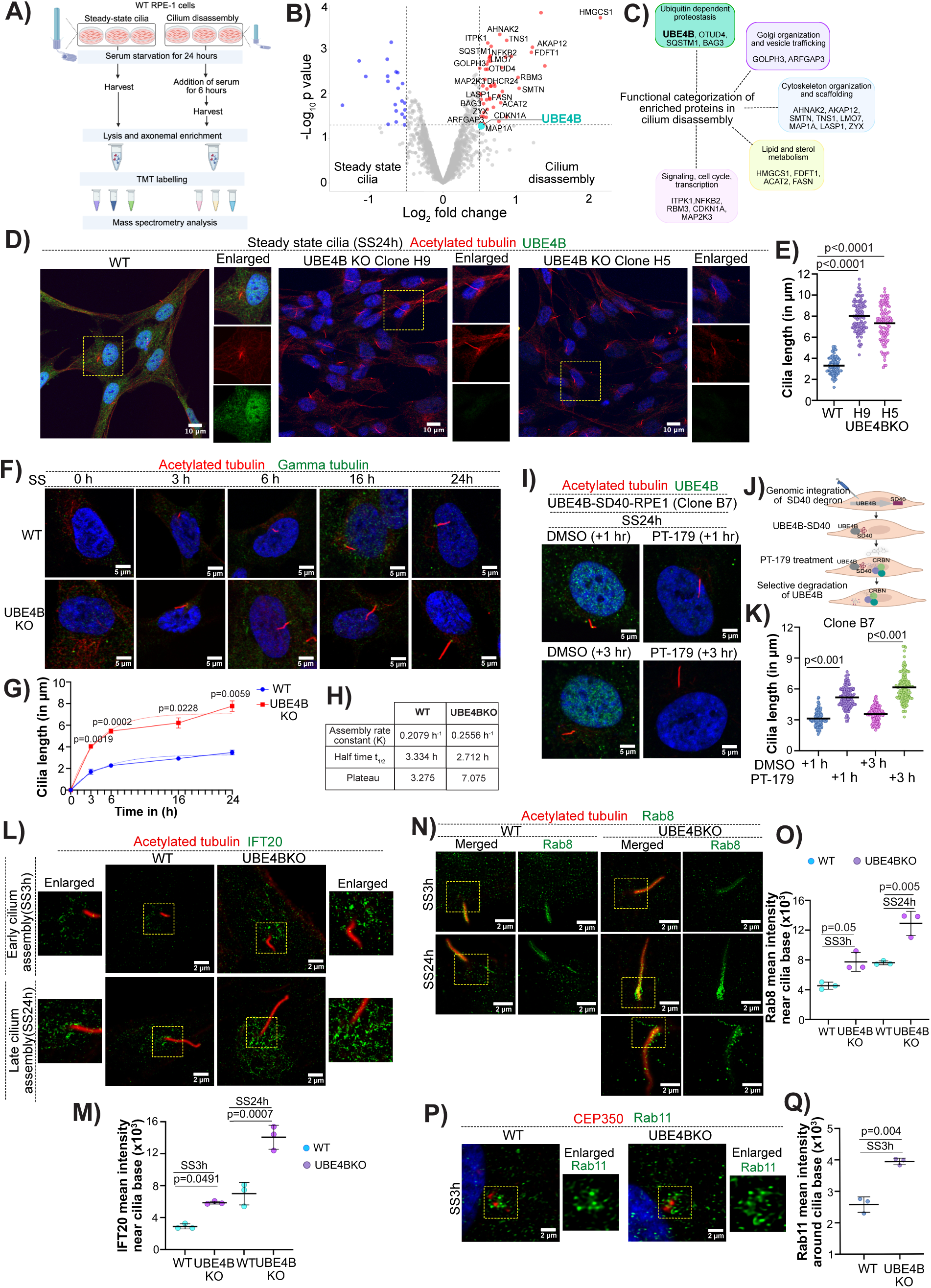
Ubiquitin ligase UBE4B regulates cilium length and pre-ciliary vesicle trafficking. **A-C, A)** schematic representation (created in Biorender) of the experimental workflow used for comparative acetylated tubulin interactome analysis by quantitative mass spectrometry. **B)** volcano plot showing proteins identified after acetylated tubulin pulldown under steady state cilia (24 hours of serum starvation) and cilium disassembly conditions (24 hours of serum starvation followed by 6 hour-s of serum addition). Differentially regulated proteins are depicted in red (enriched in cilium disassembly, p-value < 0.05, Log_2_ fold change> 0.5) or blue (enriched in steady state cilia, p-value < 0.05, Log_2_ fold change < -0.5). P-values were derived by limma. UBE4B is highlighted in cyan. **C)** GO analysis of enriched proteins during cilium disassembly. **D-E, D)** Representative images from confocal microscopy of WT and two independent UBE4B knockout (KO) RPE-1 clones (H9 and H5) that were serum starved for 24 hours (red, acetylated tubulin; green, UBE4B). Insets show enlarged views of the region indicated by yellow box. Scale bars, 10 μm. **E)** graph showing quantification of cilia length in WT, UBE4B KO H9 and H5 cells. Each dot represents individual cell and the black line indicates the median. n=3 independent biological replicates. Statistical significance was determined by one way ANOVA. **F-H, F)** Confocal microscopy of WT and UBE4B KO RPE-1 cells following serum starvation for 0, 3, 6, 16, or 24 h to monitor ciliary assembly dynamics. Representative images are shown (red, acetylated tubulin; green, gamma tubulin). Scale bars, 5 μm. **G)** graph showing quantification of mean cilia length at indicated time points in WT and UBE4B KO cells from n=3 independent biological replicates; Data is presented by mean ± S.D. Statistical analysis by two-way ANOVA. **H)** Table showing the ciliary assembly rate constant (k), half-life (t_1/2_), Plateau for WT and UBE4B KO cells. **I-K, I)** Confocal microscopy of UBE4B-SD40-RPE-1 (clone B7) cells, serum starved for 24 hours and then treated with DMSO or PT-179 for 1 h or 3 h. Representative images are shown (red, acetylated tubulin; green, UBE4B). Scale bars, 5 μm. **J)** Schematic representation of UBE4B-SD40-RPE-1 cell line generation (part of this image was created in Biorender). **K)** graph showing quantification of cilia length. Each dot represents individual cells, black line indicates the median, n=3 independent biological replicates; Statistical significance was determined by two-way repeated measures ANOVA. **L-M, L)** STED microscopy of WT and UBE4B KO RPE-1 cells that were serum starved for either 3 h or 24 h and stained for IFT20 (green) and acetylated tubulin (red). Representative tau-STED processed images are shown. Insets show enlarged views of the region indicated by yellow boxes. Scale bars, 2 μm. **M)** graph showing quantification of IFT20 mean fluorescence intensity near the ciliary base. Each data point represents mean of one biological replicate, n=3 independent biological replicates. Data represented as mean ± SD. Statistical significance was assessed by two-way ANOVA. **N-O, N)** Representative tau-STED processed images from STED microscopy of WT and UBE4B KO RPE-1 cells following serum starvation for 3 h or 24h and stained for Rab8 (green) and acetylated tubulin (red). Scale bars, 2 μm. **O)** graph showing quantification of Rab8 mean fluorescence intensities near the ciliary base. Each data point represents mean of one biological replicate, n=3 independent biological replicates. Data are presented as mean ± SD. Statistical significance was determined by two-way ANOVA. **P-Q, P)** Confocal microscopy of WT and UBE4BKO RPE-1 cells following 3h of serum starvation. Representative images processed using adaptive lightning are shown-Rab11 (green) and CEP350 (red). Yellow boxes indicate the regions enlarged in the corresponding Rab11 channel insets. Scale bars, 2μm. **Q)** graph showing quantification of Rab11 mean fluorescence intensities in the pericentriolar region. Each data point represents the mean value from one biological replicate (n = 3 independent biological replicates). Data are presented as mean ± SD. Statistical significance was analyzed using an unpaired two tailed t test.

To determine whether UBE4B regulates cilium size, we depleted UBE4B in RPE-1 cells using siRNA and induced cilium formation by depriving the cells of serum for 24 hours. Strikingly, cells with depleted UBE4B assembled 2-3-fold longer cilia compared to control cells (**Figure S1C, D, E**). We next generated UBE4B KO cells using CRISPR/Cas9 which phenocopied this effect, with two independent UBE4B KO RPE-1 clones displaying several-fold longer cilia than the wild-type (WT) RPE-1 cells (**Figure 1D, E, S1F**). We observed similar increase in cilium length in UBE4BKO cells compared to WT cells when probed with another ciliary marker ARL13B (**Figure S1G, H**).

The phenotype of longer cilia in UBE4B KO cells could be due to the failure of the ciliary length control system arising from altered ciliary assembly and/or disassembly^5,28,29^. To test if longer cilia in UBE4B KO cells are a result of an unchecked faster assembly of the cilium, we monitored the assembly kinetics of the cilium in both WT and UBE4B KO RPE-1 cells that are serum-deprived for different durations (0-24 hours). Already at 3h post the serum deprivation, UBE4B KO RPE-1 cells assembled ∼2 times longer cilia compared to the WT cells (**Figure 1F, G**). This reveals that UBE4B restrains ciliary growth from the very early stages of ciliogenesis. UBE4B KO cells had a higher assembly rate constant (K) (UBE4BKO ∼0.2556 h^-1^ > WT∼ 0.2079 h^-1^) and a lower half-time (t_1/2_) (UBE4BKO ∼2.712 h < WT∼ 3.334 h) (**Figure 1H**), suggesting accelerated cilium assembly, compared to WT cells.

To further test if the role of UBE4B is maintained during the steady state of the cilium, we generated RPE-1 cell line, where UBE4B is endogenously tagged with small peptide degron SD40 (UBE4B-SD40-RPE-1)^30^(**Figure 1I, J, S1I-K**), which allows for rapid and temporal degradation of UBE4B. Cells were first serum-starved for 24 hours to induce ciliogenesis and were subsequently treated with PT-179 for 1 or 3 hours to induce degradation of UBE4B. Notably, PT-179 treatment led to a significant increase in cilium length within 1 hour (**Figure 1I, K, S1I-L**) indicating that UBE4B limits the size of the cilium not only during initial stages of cilium assembly but also during the steady state of the cilium assembly.

We also examined whether cilium disassembly dynamics were delayed in UBE4B KO cells (**Figure S1M, N)**. The mean cilium disassembly rate and half-life of WT cells, following serum addition were ∼0.143 h^-1^ and ∼4.856 h respectively. The UBE4BKO cells had a relatively lower mean cilium disassembly rate ∼0.118 h^-1^ and as a result higher half-life ∼5.926 h, suggesting slower disassembly in UBE4BKO cells (**Figure S1M-O**).

Because cilium length is generally thought to be determined by IFT dynamics, we next examined whether UBE4B directly regulates the levels or the localization of the intraflagellar transport (IFT) complex^31,32^. Immunofluorescence analysis of multiple ciliary markers, including IFT88, the retrograde motor protein dynein and centriolar markers γ tubulin/CEP350 revealed no notable differences between WT and UBE4B KO cells during either cilium assembly or disassembly, aside from the increase in ciliary length (**Figure S2A, B, 1F, S1G, M**). Furthermore, Sonic hedgehog (Shh) pathway activation (by SAG treatment) triggered GPR161 exit^33^ from cilia in UBE4B KO cells, indicating that IFT is not inhibited (**Figure S2C**).

As IFT appeared unaffected, we next asked whether UBE4B regulates the earlier trafficking events that precede axoneme extension. During ciliogenesis, in coordination with the axonemal growth, specialized pre-ciliary vesicles become concentrated around the basal body and provide new membranes and proteins to initiate and sustain cilium growth^17^. Transport of these pre-ciliary vesicles to the mother centriole and extension of the initial ciliary membrane depend on many crucial factors including IFT20 and the small GTPases Rab8, Rab11^18–21^. UBE4B KO RPE-1 cells serum starved for either 3 hours or 24 hours exhibited increased accumulation of IFT20 near the base of cilia compared to WT cells (**Figure 1L, M**). Loss of UBE4B also display elevated transport of pre-ciliary vesicles to the base of the cilium as we observed significantly elevated levels of Rab8 (**Figure 1N, O)** and Rab11 puncta (**Figure 1P, Q, Figure S2D)** at the ciliary base upon 3 hours or 24 hours of serum starvation in UBE4B KO cells compared to WT cells. These data indicate that UBE4B controls cilium size by regulating pre-ciliary vesicle transport.

### E3 ubiquitin ligase activity of UBE4B restricts pre-ciliary vesicle recruitment and suppresses ciliogenesis

UBE4B is a highly conserved U-box type of E3 ligase found across eukaryotes. To determine whether UBE4B ligase activity is required for regulating pre-ciliary vesicle trafficking and cilium growth, we overexpressed either WT UBE4B (UBE4B GFP) or a catalytically inactive mutant UBE4B (UBE4B L1107D/M1108D GFP) in UBE4B KO RPE-1 cells. Strikingly, transient overexpression of WT UBE4B resulted in a near-complete loss of primary cilia, as shown by acetylated tubulin (**Figure 2A, B)** and ARL13B (**Figure 2C**). The loss of cilia induced by transient UBE4B overexpression was further confirmed by live-cell imaging using mCherry-ARL13B and UBE4B GFP (**Figure S3A**). Most cells overexpressing UBE4B also showed a unique acetylated tubulin staining extended around the cytoplasm (**Figure 2A, upper panel**). While the cause for this accumulation of acetylated tubulin in the cytosol is unclear at this point, it might be due to the defects in trafficking of α-Tubulin acetyl transferase (α-TAT) into the cilium^34^. Importantly, overexpression of the E2-binding-deficient mutant of UBE4B which lacks the ubiquitin ligase activity failed to induce cilia loss in RPE-1 cells (**Figure 2A-C**), demonstrating that UBE4B ligase activity is essential to suppress ciliogenesis and regulate pre-ciliary vesicle trafficking.

**Figure 2:**
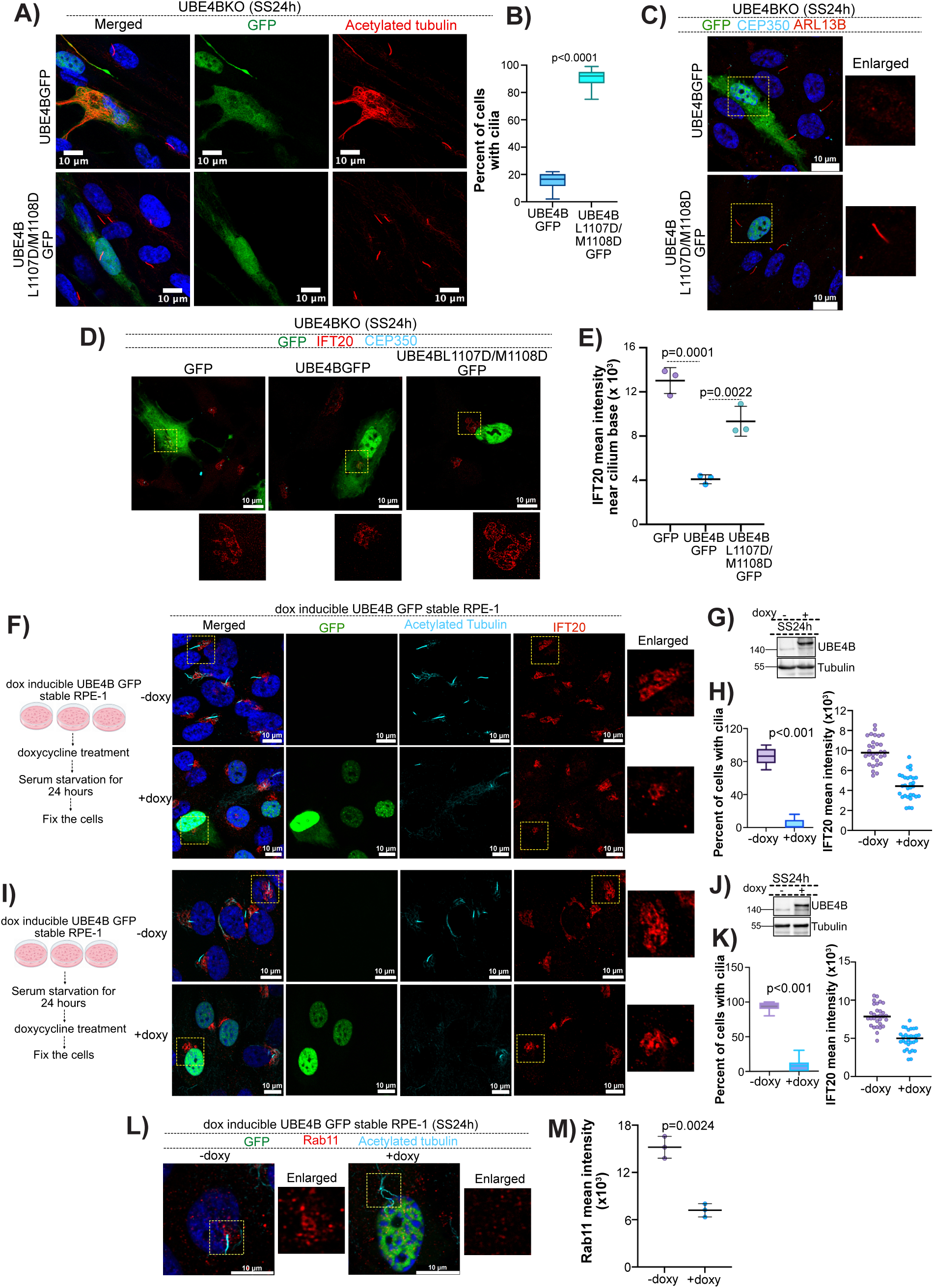
E3 Ubiquitin ligase activity of UBE4B suppresses ciliogenesis and pre-ciliary vesicle recruitment. **A-B, A)** Confocal microscopy of UBE4B KO RPE-1 cells transfected with either WT UBE4BGFP or an E2-binding-deficient mutant (UBE4B L1107D/M1108D GFP) and then serum starved for 24 h. Representative images are shown (GFP, green; acetylated tubulin, red). Scale bars, 10μm. **B)** graph quantifying the percentage of ciliated cells under each condition. n=3 independent biological replicates. Statistical significance was determined by paired two-tailed t-test. **C)** Confocal microscopy of UBE4B KO RPE-1 cells overexpressed with WT UBE4BGFP or UBE4B L1107D/M1108D GFP, serum starved for 24 h, and stained for ARL13B (red) and CEP350 (cyan). Representative images are shown. Insets show enlarged views of ARL13B from the region indicated by yellow box. Scale bars, 10μm. **D-E, D)** STED microscopy of UBE4B KO RPE-1 cells transfected with GFP, WT UBE4B GFP, or UBE4B L1107D/M1108D GFP and then serum starved for 24 h. Representative tau-STED processed images are shown (IFT20, red; CEP350, cyan). Scale bars, 10 μm. Insets show enlarged views of IFT20 from the regions indicated by yellow boxes. **E)** graph quantifying IFT20 mean fluorescence intensity near the ciliary base across conditions. Data represents mean ± SD from n = 3 independent biological replicates, with each data point representing mean value of one biological replicate. Statistical significance was determined by ordinary one-way ANOVA. **F-K,** (**F, I,)** schematic representation of the two experimental paradigms using doxycycline-inducible UBE4B GFP stable RPE-1 cells (created in Biorender). In the first paradigm (F), doxycycline was added overnight before 24 h of serum starvation. In the second (I), cells were serum starved for 24 h followed by overnight doxycycline treatment. **(F, I)** Confocal microscopy of UBE4B GFP stable RPE-1 cells treated as indicated and stained for acetylated tubulin (cyan) and IFT20 (red). Representative images are shown. Scale bars, 10 μm. Insets show enlarged views of IFT20 from the regions marked by yellow boxes. **(G, J)** corresponding immunoblots confirming induction of UBE4BGFP expression following doxycycline treatment. **(H, K)** Graphs quantifying the percentage of ciliation and IFT20 mean fluorescence intensity around the ciliary base under each condition. n=2 independent biological replicates, statistical analysis by unpaired two-tailed t test. **L-M, L)** confocal microscopy of UBE4B GFP stable RPE-1 cells, serum starved for 24 h followed by overnight doxycycline induction. Representative images are shown (Rab11, red; acetylated tubulin, cyan). Insets showing enlarged views of Rab11 from yellow box marked area. Scale bars 10 μm. **M)** graph quantifying Rab11 mean fluorescence intensity at the pericentriolar region. Data represents mean ± SD from n = 3 independent biological replicates, with each data point representing mean value of one biological replicate. Statistical analysis by unpaired t test.

Consistent with a role in vesicle transport to the ciliary base, UBE4B overexpression in UBE4B KO cells markedly reduced IFT20 accumulation near the cilia-base compared to GFP-expressing control cells or catalytic dead UBE4B expressing cells (**Figure 2D, E**). Similar decrease in IFT20 was also observed upon UBE4B GFP overexpression in WT RPE1 cells (**Figure S3B**). Previous studies have shown that strong knockdown or knockout of IFT20 leads to impaired ciliogenesis^35,36^ which may explain the loss of cilia upon UBE4B overexpression (**Figure 2A-C**). We could also see reduction in IFT20 levels by immunoblotting upon UBE4B GFP overexpression. However, the overall levels of other IFT proteins IFT88/IFT81 did not change (**Figure S3C**, **D**).

Next, we asked if overexpression of UBE4B can also lead to loss of cilia in RPE-1 cells that have a fully assembled steady-state cilium. To test this, we generated a doxycycline-inducible UBE4B-GFP RPE-1 cell line (**Figure S3E**). Induction of UBE4B expression before ciliogenesis (24 hours of serum starvation), caused consistent cilia loss as well as decrease in IFT20 signal (**Figure 2F-H**) also in this inducible expression system. Importantly, induction of UBE4B after 24 h of serum starvation also caused loss of existing cilia (**Figure 2I-K**), indicating that UBE4B-mediated regulation of pre-ciliary vesicular transport is essential for both the assembly and sustenance of normal cilium. Doxycycline induced UBE4B expression after 24 hours of serum starvation also reduced Rab11 puncta around the base of cilia indicating that regulation of pre-ciliary vesicle trafficking by UBE4B is also active during the steady state of the cilium assembly (**Figure 2L, M**). Across all induction paradigms, UBE4B overexpression consistently reduced IFT20/ Rab11 accumulation at the ciliary base (**Figure 2D**, **F, I****, S3B, C, E**), mirroring the reciprocal increase observed in UBE4B-KO cells. Together, these data demonstrate that UBE4B ligase activity limits ciliary growth by restricting pre-ciliary vesicle recruitment to the ciliary base. Overall, increasing or decreasing UBE4B activity produced reciprocal effects on ciliogenesis and pre-ciliary vesicle accumulation, consistent with UBE4B acting as a dosage-dependent negative regulator of ciliary growth.

### UBE4B ubiquitinates MYH9 and MYH10 to control pre-ciliary vesicle trafficking

Given that UBE4B requires its ubiquitin ligase activity to restrict pre-ciliary vesicle recruitment and suppress ciliogenesis, we next sought to identify downstream substrates that mediate this effect. We performed tandem ubiquitin-binding entity (TUBE) pull-downs from WT and UBE4B KO RPE-1 cells during both cilium assembly and disassembly, followed by quantitative proteomics (**Figure 3A**). Non-muscle myosin heavy chain proteins MYH9, MYH10 and MYH14 emerged as prominently ubiquitinated in WT RPE-1 cells compared to UBE4B KO (**Figure 3B, C**). Because MYH9 and MYH10 are broadly expressed and have established roles in cytoskeletal organization and membrane trafficking, and MYH14 function is found to be redundant with MYH9 and MYH10^37,38^ we focused subsequent analyses on these two candidates. DiGly remnant profiling during cilium disassembly independently identified several ubiquitinated lysine residues on MYH9 and MYH10 that were enriched in WT cells compared with UBE4B KO cells (**Figure 3D, E**), providing orthogonal evidence of UBE4B-dependent ubiquitination of both proteins. In addition to MYH9 and MYH10, diGLY proteomics further identified reduced ubiquitination of the non-muscle myosin-associated chaperone UNC45A in UBE4B KO cells, suggesting that UBE4B may regulate both non-muscle myosins and their chaperone.

**Figure 3:**
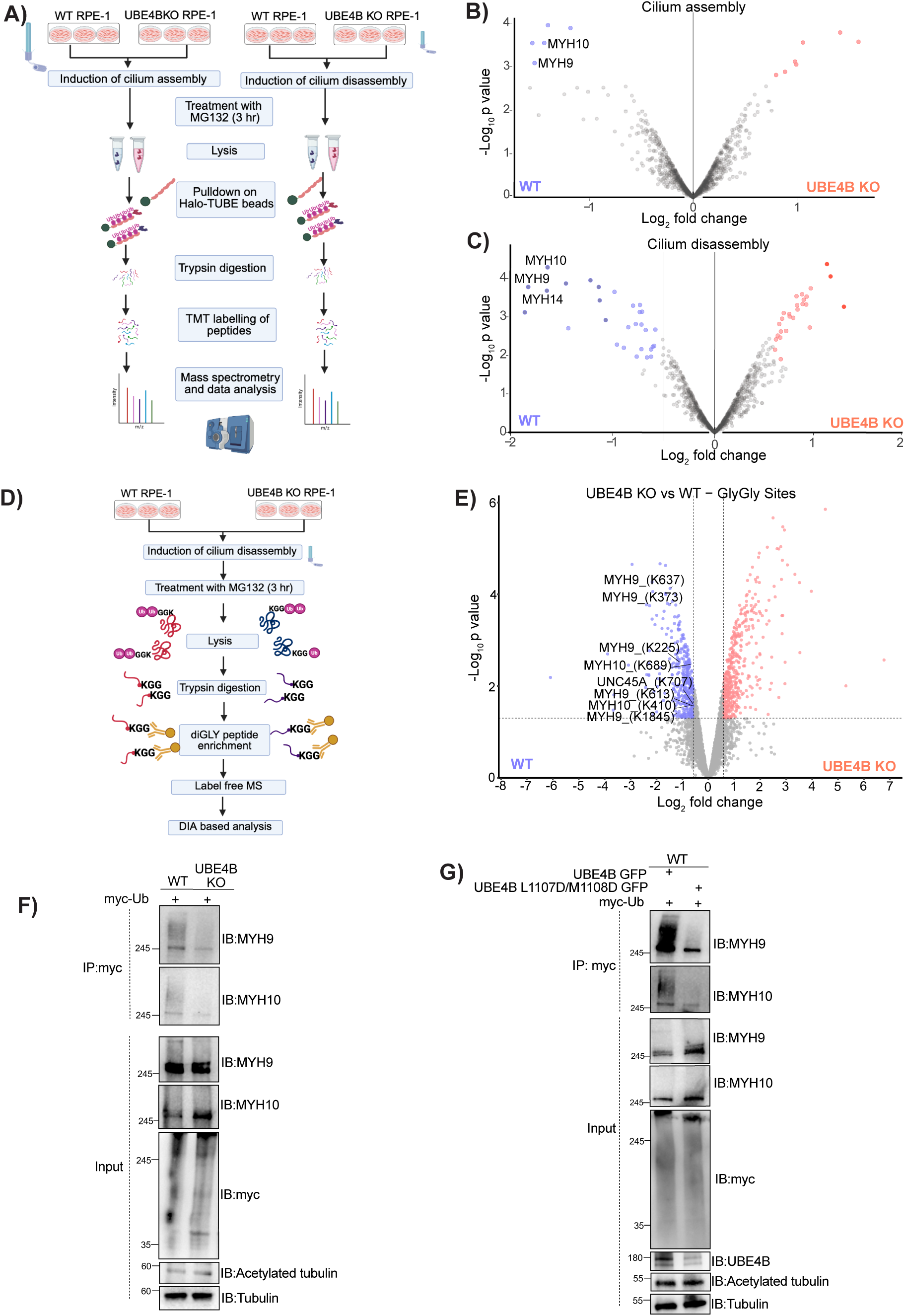
UBE4B regulates the ubiquitination of MYH9 and MYH10. **A-C, A)** schematic representation of the experimental workflow for TUBE pulldown and quantitative proteomics analysis (created in Biorender). **(B, C)** volcano plots showing ubiquitinated proteins enriched after TUBE pulldown between WT and UBE4B KO RPE-1 cells during **B)** cilium assembly (SS24h) and **C)** cilium disassembly (SS24h + 3 h serum). P values were derived by limma. Proteins annotated as hits are shown in dark blue or dark red (fdr <= 0.05 & |Log_2_ fold change| >= 1) whereas candidate proteins are shown in light blue or light red (fdr <= 0.2 & |Log_2_ fold change| >= 0.58). MYH9, MYH10 and MYH14 have been indicated. **D-E, D)** schematic representation of the experimental workflow of diGly ubiquitin remnant profiling (created in Biorender). **E)** log_2_ fold change and p-values of diGly sites between WT and UBE4B KO RPE-1 cells identified in n = 3 biologically independent experiments. DIA-based MS spectra were searched with Spectronaut, and p-values were derived by Limma analysis. Significantly upregulated sites (p-value < 0.05, Log2FC > 0.585) in UBE4B KO cells are highlighted in red, and downregulated sites (p-value < 0.05, Log2FC < -0.585) are highlighted in blue. **F)** Immunoblot analysis of MYH9 and MYH10 ubiquitination. WT and UBE4B KO RPE-1 cells were transfected with Myc-tagged ubiquitin (myc-Ub) and serum starved for 24 h. Cells were then treated with serum and 15 μM MG132 for 3 h prior to lysis. Ubiquitinated proteins were enriched by Myc-Trap immunoprecipitation and analyzed by immunoblotting to assess ubiquitination of MYH9 and MYH10. **G)** Immunoblot analysis of MYH9 and MYH10 ubiquitination in WT RPE-1 cells expressing UBE4B GFP or UBE4B L1107D/M1108D GFP. Cells were co-transfected with the indicated UBE4B constructs and myc-Ub, followed by 24 h of serum starvation. Cells were then treated with serum and 15 μM MG132 for 3 h before lysis. Cell lysates were subjected to Myc-Trap immunoprecipitation to enrich ubiquitinated proteins, followed by immunoblot analysis to assess MYH9 and MYH10 ubiquitination.

To further validate UBE4B-mediated ubiquitination of MYH9 and MYH10, we overexpressed myc-Ubiquitin (myc-Ub) in WT and UBE4B KO RPE-1 cells followed by myc-trap immunoprecipitation. Enrichment of ubiquitinated MYH9 and MYH10 forms (appears as a smear) was present only in WT cells, but not in the UBE4B KO counterpart (**Figure 3F**). Co-expression of WT UBE4B GFP with myc-Ub resulted in strong enrichment of ubiquitinated MYH9 and MYH10 in myc-trap immunoprecipitates. In contrast, ubiquitination was not detected in cells expressing the E2-binding deficient UBE4B L1107D/M1108D GFP mutant (**Figure 3G**) demonstrating that UBE4B ligase activity is required for ubiquitination of both MYH9 and MYH10. Consistently, we also observed that the levels of MYH9 and MYH10 inversely correlated with the expression of wildtype UBE4B, but not the ligase-dead UBE4B (**Figure 3G**) indicating MYH9 and MYH10 ubiquitination by UBE4B triggers its degradation. Pharmacological inhibition of the proteasome increased basal levels of MYH9 and MYH10 in WT RPE-1 cells (**Figure S4A**), indicating that UBE4B targets these proteins for proteasomal degradation.

Interestingly, MYH10 has been previously shown to be important for ciliogenesis in different studies^39–42^. Previous studies also reported abnormal accumulation of acetylated tubulin in ES cells depleted of MYH9 as well as NIH/3T3 cells depleted of MYH10, similar to what we observed in UBE4B overexpressing RPE-1 cells^42,43^ (**Figure 2A, upper panel**).

Functionally, transient overexpression of UBE4B disrupted the MYH9 network, while selectively reducing MYH10 abundance (**Figure S4C, D**), further supporting a direct regulation of MYH9/10 by UBE4B. Together, these findings establish MYH9 and MYH10 as *bona fide* substrates of UBE4B and identify ubiquitination of non-muscle myosins as the molecular mechanism linking UBE4B activity to the regulation of pre-ciliary vesicle transport and cilium size control.

### MYH9 and MYH10 act downstream of UBE4B to regulate pre-ciliary vesicle transport and ciliary growth

To directly test whether MYH9 and MYH10 mediate the longer cilia phenotype observed upon loss of UBE4B, we depleted MYH9 or MYH10 in UBE4B KO RPE-1 cells. Knockdown of either protein restored ciliary length in UBE4B KO cells to near-steady-state levels compared to control siRNA-treated cells (**Figure 4A-D**), indicating that elevated MYH9 or MYH10 contributes to the ciliary elongation phenotype caused by UBE4B loss. Dual knockdown of MYH9 and MYH10 produced a slightly stronger rescue of cilium length toward steady-state levels compared with knockdown of either protein alone (**Figure 4A-D**). Together these rescue experiments position MYH9 and MYH10 downstream of UBE4B in the pathway controlling cilium size.

**Figure 4:**
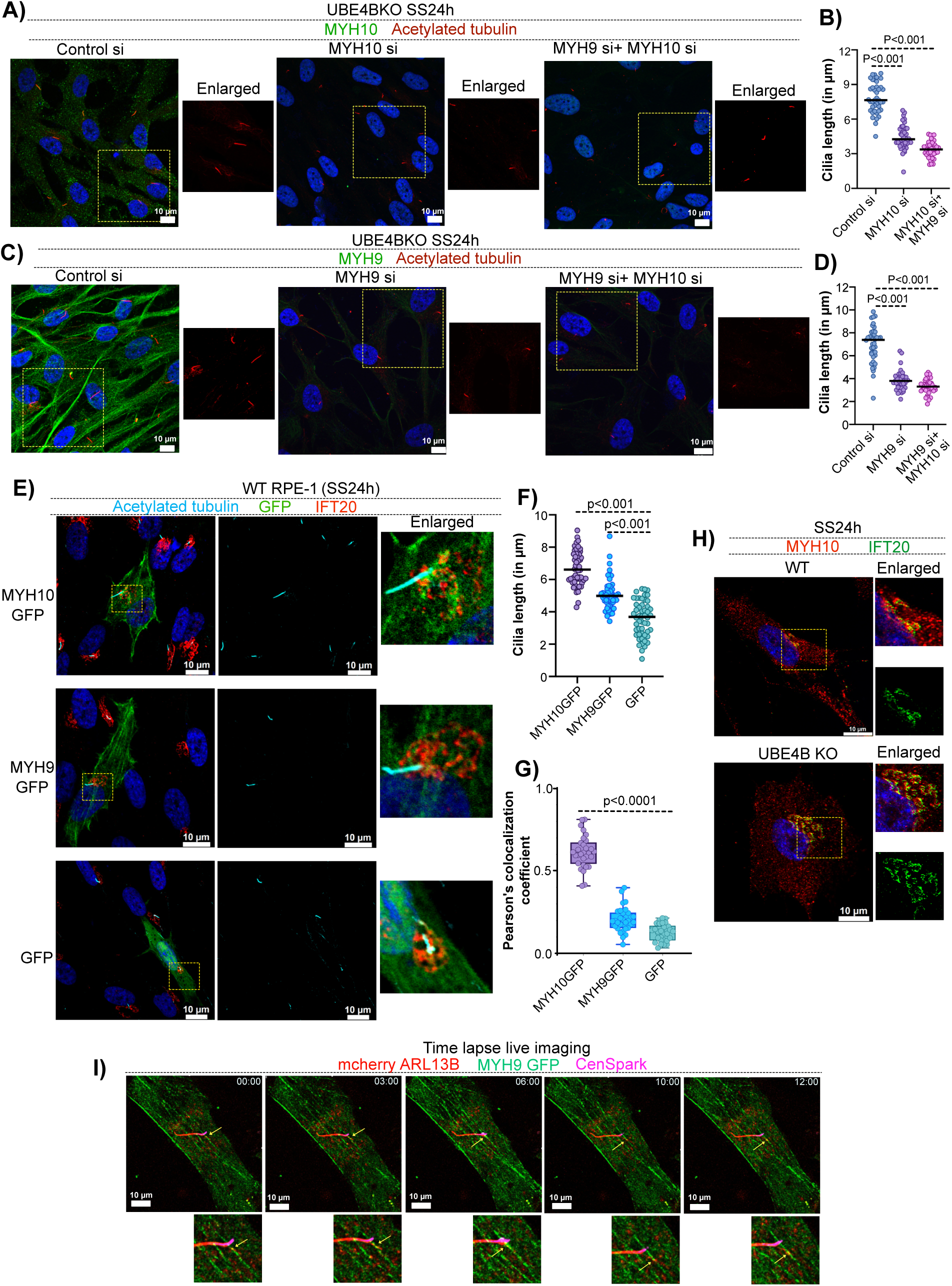
MYH9 and MYH10 act downstream of UBE4B to regulate primary cilia length and pre-ciliary vesicle transport. **A-B, A)** Representative images from confocal microscopy of UBE4B KO RPE-1 cells, reverse transfected with control siRNA, MYH10 siRNA, or combination of MYH9 + MYH10 siRNAs, followed by 24h of serum starvation. Cells were stained for MYH10 (green) and acetylated tubulin (red). Insets show enlarged view of acetylated tubulin from the regions indicated by yellow boxes. Scale bars, 10 μm. **B)** graph showing quantification of primary cilia length across conditions from 3 independent biological replicates, with the median value marked by black line. Statistical significance was determined by ordinary one-way ANOVA. **C-D, C)** Confocal microscopy of UBE4B KO RPE-1 cells reverse transfected with either control siRNA or MYH9 siRNA, or combination of MYH9 and MYH10 siRNAs. Post transfection, cells were serum starved for 24 h, fixed and stained for MYH9 (green) and acetylated tubulin (red). Representative images are shown. Insets show enlarged views of acetylated tubulin from the regions marked by yellow boxes. Scale bars, 10 μm. **D)** graph quantifies ciliary length in the indicated conditions from n= 3 independent biological replicates, black line indicates the median. Statistical significance was measured by ordinary one-way ANOVA. **E-G, E**) Confocal microscopy of WT RPE-1 cells transfected with GFP, MYH9 GFP, or MYH10 GFP constructs followed by serum starvation for 24 h. Cells were stained for acetylated tubulin (cyan) and IFT20 (red). Representative images are shown. Insets show enlarged views of the merged channel from yellow box marked area. Scale bars, 10 μm. **F)** quantification of primary cilia length. Statistical significance was measured by ordinary one-way ANOVA. n= 3 independent biological replicates. **G)** Pearson’s correlation coefficient analysis of MYH10 GFP and IFT20 colocalization. Statistical significance was determined by one-way ANOVA. **H)** Confocal microscopy of WT and UBE4B KO RPE-1 cells serum starved for 24 h followed by fixation and co-staining for MYH10 (red) and IFT20 (green). Representative adaptive-lightning processed images are shown. Insets show enlarged views of merged and IFT20 channel from the regions indicated by yellow boxes. Scale bars, 10 μm. **I)** Representative frames from live cell imaging of mcherry ARL13B, MYH9GFP and Censpark in RPE1 cells. Scale bars, 10μm. Arrows indicate the ARL13B vesicles on MYH9 tracks both in the frames and the insets.

Consistent with previous reports^40^, depletion of MYH10 in WT RPE-1 cells severely impaired ciliogenesis, resulting in a reduced fraction of ciliated cells (**Figure S5A, B**). However, in contrast to Rao *et al.,* 2014^40^, reporting enhanced ciliogenesis upon MYH9 depletion, we observed reduction as well in the percentage of ciliated WT RPE-1 cells following MYH9 knockdown (**Figure S5A, C**).

Conversely, overexpression of MYH9 GFP or MYH10 GFP in WT RPE-1 cells significantly increased ciliary length compared to GFP controls (**Figure 4E, F**), phenocopying the elongated cilia observed in UBE4B-deficient cells. We next examined whether these myosins directly associate with pre-ciliary trafficking machinery. Immunofluorescence analysis revealed partial colocalization of MYH10 GFP with IFT20 at the ciliary base (**Figure 4E, G**). This colocalization was robust and reproducible in both WT and UBE4B KO RPE-1 cells, where endogenous MYH10 and IFT20 exhibited significant spatial overlap (**Figure 4H**).

Remarkably, by time lapse live imaging we could directly visualize ARL13B-positive vesicles moving along MYH9 decorated filaments toward the mother centriole (**Figure 4I, Supplementary video 1,2**). Together, these findings establish MYH9 and MYH10 as downstream effectors through which UBE4B regulates pre-ciliary vesicle transport and thereby controls cilium growth and steady state size of the cilium.

### Ube4b regulates cilium length across diverse tissues and cilia types in zebrafish

To determine whether UBE4B-dependent regulation of cilium size is conserved *in vivo,* we generated *ube4b* crispants by co-injecting Crispr-Cas9 protein and gRNAs targeting *ube4b* into one-cell stage zebrafish embryos. Overall, embryos and larvae with reduced Ube4b function exhibited decreased survival compared to WT uninjected controls and *tyrosinase (tyr)* crispants (negative controls) (**Figure 5A**). A phenotypic analysis of *ube4b* crispants revealed multiple developmental abnormalities consistent with ciliopathy-associated defects^44,45^, including impaired anterior-posterior (A-P) axis formation, pericardial edema, abnormal brain morphology and increased tail curvature between 24 and 120 hours post-fertilization (hpf), in line with reduced *ube4b* mRNA expression (**Figure 5B, C, S6A, B**).

**Figure 5:**
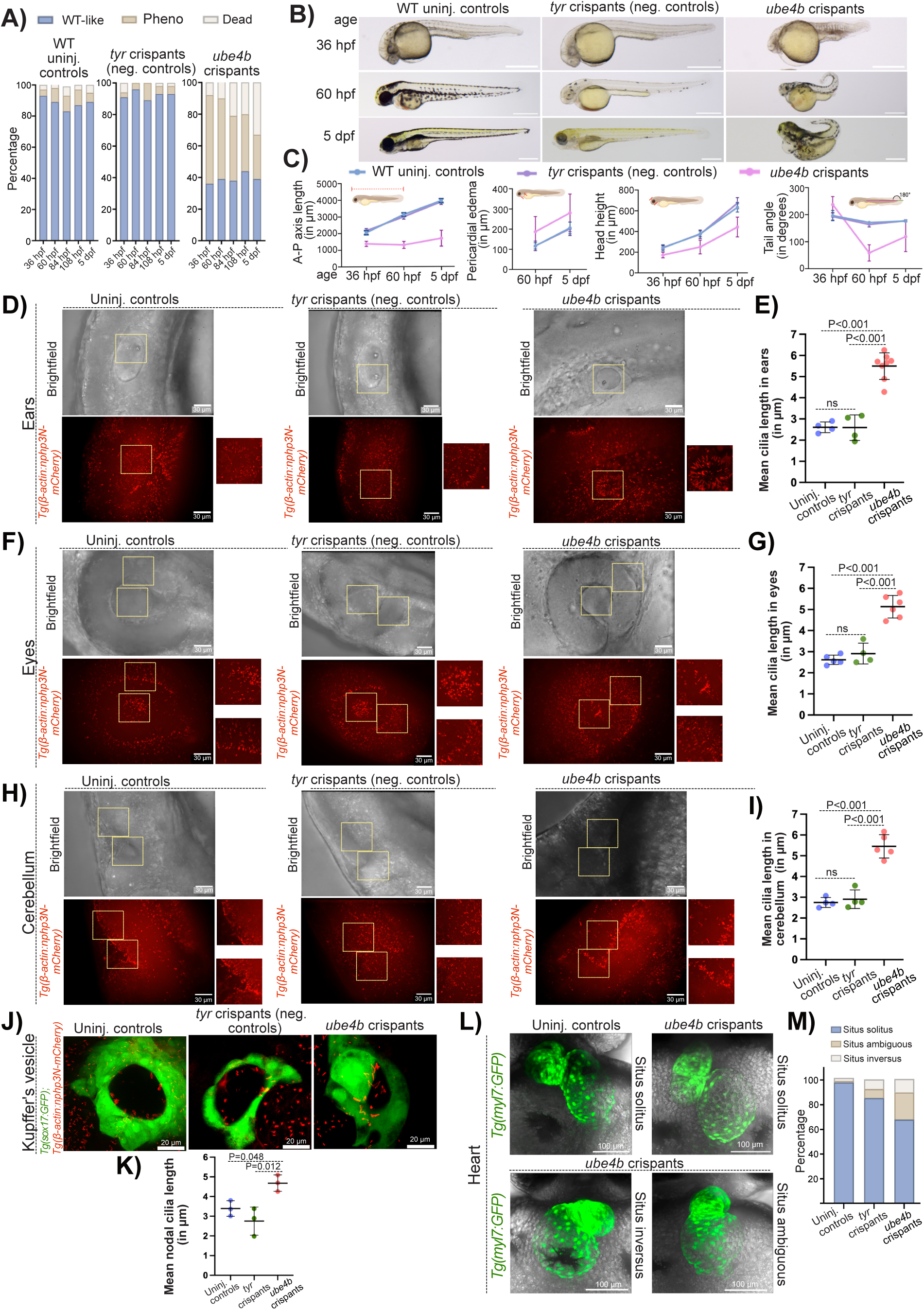
*ube4b* regulates cilium length across diverse tissues and cilia types in zebrafish. **A)** Phenotypic distribution of uninjected WT, *tyr* crispants (negative controls) and *ube4b* crispants at 36 hpf, 60 hpf, 84 hpf, 108 hpf and 5 dpf (n uninj. WT: 152, 150, 108, 101, 97; n *tyr* crispants (negative controls): 148, 46, 45, 42, 42; n *ube4b* crispants: 307, 302, 192, 164, 165). Statistics: χ²test for each developmental stage comparing the distribution of phenotypes between conditions: χ² (4), = 221.0 (36 hpf), 131.6 (60 hpf), 80.25 (84 hpf), 68.42 (108 hpf), 94.43 (5 dpf); P<0.0001 at all stages. **(B)** Representative brightfield images of phenotypes at 36 hpf, 60 hpf and 5 dpf. Scale bars = 500 µm. **(C)** Quantifications from brightfield images (B) of anterior-posterior (A-P) axis length, pericardial edema, head height, and tail angle. Statistics: Two-way ANOVA with Tukey’s multiple comparison test for A-P axis length: uninj. WT vs *tyr* crispants at different stages: P=0.6623, P=0.6762, P=0.9063; uninj. WT vs *ube4b* crispants: P<0.0001 at all stages; *tyr* crispants vs *ube4b* crispants: P<0.0001 at all stages; pericardial edema: uninj. WT vs *tyr* crispants: P>0.9999, P=0.9924; uninj. WT vs *ube4b* crispants: P=0.1529, P=0.0563; *tyr* crispants vs *ube4b* crispants: P=0.1562, P=0.0411; head height: uninj. WT vs *tyr* crispants: P=0.9923, P=0.9909, P=0.4436; uninj. WT vs *ube4b* crispants: P=0.0593, P=0.0009, P<0.0001; *tyr* crispants vs *ube4b* crispants: P=0.0683, P=0.0013, P<0.0001; tail angle: uninj. WT vs *tyr* crispants: P=0.9685, P=0.9072, P=0.9975; uninj. WT vs *ube4b* crispants: P=0.0270, P<0.0001, P<0.0007; *tyr* crispants vs *ube4b* crispants: P=0.0255, P<0.0001, P<0.0005). A-P axis length n at different stages: uninj. WT: 10, 6, 6; n *tyr* crispants: 7, 6, 6; n *ube4b* crispants: 6, 6, 16; pericardial edema: n uninj. WT: 6, 6; n *tyr* crispants: 6, 6; n *ube4b* crispants: 6, 14; head height: n uninj. WT : 10, 6, 6 ; n *tyr* crispants : 7, 6, 6 ; n *ube4b* crispants : 6, 6, 14 ; tail angle : n uninj. WT: 10, 6, 6; *tyr* crispants: 7, 6, 6; *ube4b* crispants: 6, 6 13. Data are presented as mean ± SD. Zebrafish illustrations were generated using Biorender. **D-I, (D, F, H)** Representative maximum-intensity projections of cilia (red, *Tg* (*β-actin:nphp3N-mCherry*)), and brightfield images from the ears, eyes, and cerebellum of uninjected controls, *tyr* crispants (negative controls) and *ube4b* crispant embryos (∼24 hpf). Insets show enlarged views of the regions marked by yellow boxes. Scale bars = 30 μm. **(E, G, I)** Mean cilium length was calculated for each embryo, and group comparisons between uninjected controls, *tyr* crispants (negative controls) and *ube4b* crispants are shown. The number of embryos that were analysed for each condition are the following: uninjected controls, n=4 for ears; n=5 for eyes; n=4 for cerebellum; *tyr* crispants (negative controls) n=4 for ears, eyes and cerebellum; *ube4b* crispants, n=8 for ears, n=6 for eyes, n=5 for cerebellum. Each data point in the mean cilium length graph represents one independent embryo. Data were analyzed using a One-way ANOVA with multiple comparisons (exact P values are indicated). Data are presented as mean ± SD. **J-K, (J)** Representative maximum intensity projections of Kupffer’s vesicle (green, *Tg(sox17:GFP*)) and nodal cilia (red, *Tg*(*β-actin:nphp3N-mCherry*)) from uninjected controls, *tyr* crispants (negative controls) and *ube4b* crispant embryos. Embryos were kept at room temperature overnight prior to imaging at around the 6-somite stage, (∼14 hpf). Scale bars = 20 μm. **(K)** Mean cilium length was calculated for each embryo (n=3), and group comparisons between uninjected controls, tyr crispants (negative controls) and *ube4b* crispants are shown. Each data point in the mean cilium length graph represents one independent embryo. Data were analyzed using a One-way ANOVA (exact P values are indicated). Data are presented as mean ± SD. **L-M, (L)** Representative maximum intensity projections of the heart and the different laterality phenotypes at 48 hpf (green, *Tg(myl7:GFP)*) (ventral view). Scale bars = 100 μm. **(M)** Phenotypic distribution of laterality defects between *ube4b* crispant embryos, *tyr* crispants (negative controls) and uninjected controls at around 48 hpf. n uninjected controls: 319; n *tyr* crispants: 562; n *ube4b* crispants: 272. Statistics: χ²test comparing the distribution of phenotypes between conditions: χ² (4), =59.66, P<0.0001.

Because our cell culture-based experiments identified UBE4B as a negative regulator of ciliary growth, we next asked whether the developmental abnormalities observed in *ube4b* crispants were accompanied by altered cilium length *in vivo*. To this end, *Tg(β-actin:nphp3N-mCherry)* embryos^46^, which stably express a fluorescent fusion protein of Nephrocystin-3 (Nphp3) and mCherry, to label cilia, were either not injected or injected with gRNAs targeting *tyr* (negative controls) or *ube4b* and imaged at around 24 hpf. Imaging the ears, eyes, cerebellum, and associated brain regions revealed an increase in cilium length in primary cilia in the ears, eyes and cerebellum, as well as in motile cilia in the ears, in *ube4b* crispants relative to uninjected and *tyr* crispant controls (**Figure 5D-I).**

To further investigate whether Ube4b-dependent regulation of ciliary length also extends to another cilia type, we investigated nodal cilia in the Kupffer’s vesicle (KV), a transient embryonic structure present approximately between 10-18 hpf ^47^.While some *ube4b* crispants, similar to *tyr* crispants (negative controls), at 6-somite stage (∼14 hpf) lacked a WT-sized KV **(Figure S7**), in the ones with a larger KV, nodal cilia length was quantified and also found to be increased when compared to uninjected and *tyr* crispant controls (**Figure 5J, K**). Since the KV and its beating nodal cilia are required to generate the directional fluid flow responsible for the establishment of the left-right axis ^48–55^, we next examined whether *ube4b* deficiency also affects cardiac laterality. Notably, *ube4b* crispants displayed at a high proportion (32.6%) cardiac looping defects, with *situs inversus* (10.8%) and *situs ambiguous* (21.8%) phenotypes, unlike uninjected embryos and significantly more than *tyr* crispants (**Figure 5L, M**). These findings suggest that UBE4Bs function is not only important for cilium length homeostasis but its loss can also affect cilia-dependent developmental processes such as left-right development including cardiac laterality.

Collectively, these findings establish Ube4b as a conserved master regulator of cilium length across tissues and cilia types in zebrafish, while the developmental defects and ciliopathy-like phenotypes triggered by its loss point to a broader function beyond tissue homeostasis.

## Discussion

How cells determine the size of organelles remains one of the central questions in cell biology. Our study focuses on cilium as a model to study cilium size control and identifies a ubiquitin-dependent mechanism that controls cilium size by regulating the supply of pre-ciliary vesicles to the growing cilium. Specifically, we identify UBE4B as a previously unrecognized regulator of ciliary growth that couples ubiquitin-dependent proteostasis to vesicle trafficking at the ciliary base. Loss of UBE4B causes rapid accumulation of IFT20-, Rab11-, and Rab8-positive pre-ciliary vesicles, leading to striking ciliary elongation, whereas increased UBE4B activity suppresses ciliogenesis. Importantly, these effects occur within hours following acute UBE4B degradation and strictly depend on its ubiquitin ligase activity, demonstrating that UBE4B functions as a dynamic regulator of ciliary homeostasis rather than a developmental determinant of ciliogenesis. These findings also suggest that ciliary length is not fixed once assembled but is continuously adjusted through active ubiquitin-dependent regulation of vesicle trafficking, maintaining mature cilia in a dynamic steady state.

Mechanistically, we identify the non-muscle myosins MYH9 and MYH10 as substrates of UBE4B. Multiple lines of evidence place these motors downstream of UBE4B: both undergo UBE4B-dependent ubiquitination, their overexpression phenocopies UBE4B deficiency, and their depletion suppresses ciliary elongation caused by loss of UBE4B. Together, these findings establish ubiquitin-dependent turnover of MYH9 and MYH10 as a key event through which pre-ciliary vesicle trafficking and thereby ciliary growth is regulated.

For more than two decades, regulation of cilium size has primarily been interpreted through correlative changes in intraflagellar transport (IFT). However, no molecular mechanism regulating cilium size is known which alters either IFT frequency or precursor delivery to the ciliary base. Our findings identify regulation of pre-ciliary vesicle supply as a key determinant of cilium size. We propose that cilium size is a result of coordinated regulation of UBE4B-MYH9/MYH10 mediated pre-ciliary vesicle supply and intraflagellar transport.

The evolutionary conservation of this mechanism is particularly intriguing. The yeast orthologue of UBE4B, Ufd2, was originally characterized as an E4 enzyme that extends ubiquitin chains on pre-ubiquitinated substrates^25^. Later studies in *C. elegans* showed Ufd2 to function as an autonomous E3 ligase capable of ubiquitinating the muscle specific myosin chaperone UNC-45 and misfolded muscle myosins^56,57^. Interestingly, our diGLY proteomics analysis also showed reduced ubiquitination of the mammalian UNC-45 homologue UNC45A, chaperone for non-muscle myosins in UBE4B KO cells, suggesting that UBE4B/Ufd2 mediated ubiquitination of non-muscle myosins along with their chaperone may be evolutionarily conserved. Whether mammalian UBE4B directly catalyzes the ubiquitination of MYH9, MYH10 and UNC45A or indirectly serves as an E4 with another initiating E3 ligase needs to be further studied by biochemical reconstitution experiments.

The genomic organization of the MYH9, MYH10 and MYH14 is virtually identical, indicating that these three genes evolved from an ancestral gene duplication event^58^. All of these myosin heavy chain proteins form functional myosin II hexamer containing two MHCII-A chains, two essential light chains (encoded by the MYL6 gene) and two regulatory light chains (encoded by the MYL12A/B genes)^59^. Together they assemble into bipolar filaments that primarily generate actomyosin contractility but can also function as processive cargo transporters along parallel actin filaments^60,61^. Such actin arrays form around centrioles shortly after mitotic exit, providing a plausible route for directed transport toward the basal body^62^. We therefore propose that MYH9 and MYH10 motors drive delivery of pre-ciliary vesicles, whereas UBE4B imposes a proteostatic brake by limiting motor abundance and consequently vesicle flux. Consistent with this model, we could show movement of ARL13B-positive ciliary vesicles moving along MYH9 decorated filaments towards the basal body. These findings support that regulated degradation of non-muscle myosins establishes a checkpoint that determines the rate of membrane and cargo delivery into the growing cilium and this provides a general model of controlled cargo supply as a key determinant of organelle size.

The physiological importance of this pathway is underscored by the observation that *ube4b*-deficient zebrafish develop elongated cilia across tissues including embryonic nodal cilia, accompanied by ciliopathy-like phenotypes such as early embryonic left-right patterning defects. However, pathogenic variants in UBE4B have not yet been linked to human ciliopathies. This likely reflects the essential function of UBE4B, as complete loss of the gene results in early embryonic lethality in mice^63,64^, potentially precluding classical ciliopathy phenotypes. An interesting possibility can be therefore that partial loss of UBE4B’s function acts as a genetic modifier rather than a primary disease driver. Future studies examining genetic interactions between UBE4B and established ciliopathy genes may reveal cooperative mechanisms that influence disease penetrance and severity.

Together, our findings uncover a conserved ubiquitin-dependent mechanism that links turnover of non-muscle myosins to pre-ciliary vesicle trafficking and cilium growth. More broadly, our work identifies regulated degradation of trafficking motors as a mechanism for controlling cargo supply to a growing organelle. Analogous ubiquitin-dependent regulation of transport machinery may represent a general strategy by which cells actively determine organelle size beyond the primary cilium.

## Acknowledgement

For this research, SB was supported by “A unified approach for identifying ubiquitin ligase substrates in cellulo and in vivo” project which is funded by Impulscience® from Fondation Bettencourt Schueller; ID was supported by the European Research Council (ERC) advanced grant-ER REMODEL (101055213) and Deutsche Forschungsgemeinschaft (DFG; German Research Foundation) (259130777-SFB 1177); UM was supported by EMBO Postdoctoral Fellowship (EMBO-ALTF-185-2021) in EMBL and ERC ER REMODEL (101055213) in Institute of Biochemistry II. We thank the proteomics core facility at the EMBL for their support in data collection and analysis of mass spectrometry data. We also thank the Eukaryotic expression facility (EEF) at EMBL Grenoble for support in creating cell lines and maintaining the cell culture and the light microscopy infrastructure. We thank the M4D facility at the Institut de Biologie Structurale (IBS) Grenoble, specifically Jean-Philippe Kleman and Oleksandr Glushonkov and the Department of Developmental Genetics, specifically Radhan Ramadass for their support in confocal imaging. Censpark was a kind gift from Pierre Gonczy and Cedric Pourroy. We thank Jordan Michael Welker and Pia Aanstad for many helpful discussions and input on the zebrafish work. Biorender was used to create graphical abstracts.

## Author Contributions

S.B., I.D. and U.M. designed the research. U.M conducted the majority of the experiments. D.Y.R.S. and G.E. designed the zebrafish experiments, G.E. performed the zebrafish experiments and analyzed the phenotypes. A.G.S. and J.A. helped in designing STED microscopy experiments, J.A. helped in STED microscopy. M.A. helped in the initial UBE4B experiments. S.G. helped in generating UBE4B KO and GFP-UBE4B stable cell lines and TUBE Pulldown experiments. K.H. created constructs for UBE4B-SD40-RPE-1cell line, K.H. also created MYH9 and MYH10 constructs. H.M.M. helped with zebrafish injections. C.B. assisted with genotyping. M.R. prepared and ran the proteomics samples for Figures 1B, and 3B, C; F.S. analysed the results. U.M. prepared the samples for diGly proteomics, P.G. ran the samples, P.G. and T.M. standardized the DIA based diGly analysis method and analysed the results. U.M. analyzed the data and S.B., I.D. and U.M. interpretated the data. S.B., I.D. and U.M. wrote the manuscript. All authors read and commented on the manuscript.

## Ethics declarations

The authors declare no competing interests.

## Resource and data availability

Lead Contact: Requests for resources or information should be directed to lead contacts Ivan Dikic and Sagar Bhogaraju. All resources and data will be available upon request.

Materials availability: Plasmids and cell lines related to this study will be available upon request from the lead contacts.

Proteomics data availability: The mass spectrometry proteomics data have been deposited to the ProteomeXchange Consortium via the PRIDE partner repository with the following details:

For Figure 1B and Figure 3B, C Project Name: Control of cilium length through ubiquitination of non-muscle myosins; Reviewer access details-Project accession: PXD080285; Token: cUBpvG8LezBY

For Figure 3E, Project Name: Control of cilium length through ubiquitination of non-muscle myosins; Reviewer access details-Project accession: PXD080134; Token: bfqtF70qCAGx

## Materials and Methods

### List of Antibodies

|  |  |  |
|---|---|---|
| Acetyl-alpha-Tubulin (Lys40) (D20G3) Rabbit Monoclonal | Cell Signalling Technology | #5335S<br>RRID: AB_10544694 |
| Anti Acetylated tubulin mouse monoclonal | Sigma-Aldrich | T7451-100UL<br>RRID: AB_609894 |
| Anti Rabbit ARL13B Polyclonal | Proteintech | 17711-1-AP<br>RRID: AB_2060867 |
| Anti mouse ARL13B Monoclonal | Proteintech | 66739-1-Ig<br>RRID: AB_2341543 |
| Anti Rabbit UBE4B Polyclonal | Proteintech | 18148-1-AP<br>RRID: AB_2241281 |
| Anti Rabbit MYH9 Polyclonal | Proteintech | 111281-AP<br>RRID: AB_2147294 |
| Anti mouse MYH10 monoclonal | Proteintech | 67243-1-Ig<br>RRID: AB_2882522 |
| MYH10 [GT246] | Genetex | GTX634160<br>RRID: AB_2735278 |
| Anti Rabbit IFT20 Polyclonal | Proteintech | 13615-1-AP<br>RRID: AB_2280001 |
| GPR161 Polyclonal | Proteintech | 13398-1-AP<br>RRID: AB_2113965 |
| CEP350 (CL3423) - BSA Free | Biotechne | NBP2-59028<br>RRID: AB_2787022 |
| DYNC2H1 Polyclonal antibody | Proteintech | 29758-1-AP<br>RRID: AB_11133051 |
| IFT81 Monoclonal antibody | Proteintech | 67987-1-Ig<br>RRID:AB_10842261 |
| IFT88 Polyclonal antibody | Proteintech | 13967-1-AP<br>RRID: AB_2121979 |
| Rab11 (D4F5) XP® Rabbit mAb #5589 | Cell Signaling | 5589T<br>RRID: AB_10693925 |
| Rab8A (D22D8) XP® Rabbit mAb | Cell Signaling | 6975T<br>RRID: AB_10827742 |
| MYH10-Specific Polyclonal antibody | Proteintech | 19673-1-AP<br>RRID: AB_10858231 |
| Donkey anti-mouse Alexa 488 | Invitrogen | A21202 |
| Donkey anti-mouse Alexa 647 | Invitrogen | A31571 |
| Goat anti-mouse Alexa 546 | Invitrogen | A11003 |
| Donkey anti-rabbit Alexa 488 | Invitrogen | A21206 |
| Goat anti-rabbitAlexa 647 | Invitrogen/Life Technology | A21244 |
| Goat anti-mouse HRP | Bio-Rad | 170-6516 |
| Goat anti-rabbit HRP | Dako | P0448 |

### Chemicals

|  |  |  |
|---|---|---|
| PT-179 | MedChemExpress | HY-160695 |
| Doxycycline | Sigma-Aldrich | D9891 |
| MG132 | Selleck Chem | S2619 |
| Lipofectamine RNAiMAX | Thermo Fisher Scientific | 13778150 |
| Lipofectamine 3000 | Invitrogen | L3000015 |
| N-Ethylmaleimide | Sigma-Aldrich | E3876 |
| cOmplete, EDTA-free protease inhibitor cocktail tablets from Roche | Sigma-Aldrich | 11873580001 |
| HALO-link resin | Promega | G1914 |
| SAG ≥98% (HPLC), solid, smoothened agonist, Calbiochem® | Sigma-Aldrich | 566660 |
| Blasticidin | InvivoGen | ant-bl-1 |
| Zeocin | InvivoGen | ant-zn-1 |
| G418/ Neomycin | Sigma-Aldrich | G8168 |

### Cell lines

| hTERT RPE-1 | ATCC | CRL-4000, RRID: CVCL_4388 |
|---|---|---|
| RPE-1 FRT/TR | Jonathon Pine | https://cancertools.org/tools/cell-lines/rpe1-frt-tr-cell-line-153242/ , 153242 |
| UBE4B-KO RPE-1 | This study |  |
| UBE4B-SD40- RPE-1 | This study |  |
| UBE4B GFP stable RPE-1 | This study |  |
| GFP stable RPE-1 | This study |  |

### Plasmids

|  |  |  |
|---|---|---|
| UBE4B GFP | Addgene | <sup>65</sup> #113499 http://n2t.net/addgene:113499 ; RRID:Addgene_113499 |
| UBE4B L1107D M1108D GFP | This study |  |
| pEGFP-C1 | Clontech |  |
| Myc Ub | This study |  |
| pTRE GFP NMHCIIA | Addgene | <sup>66</sup> #10844 http://n2t.net/addgene:10844 ; RRID:Addgene_10844 |
| pTRE GFP NMHCIIB | Addgene | <sup>66</sup> #10845 http://n2t.net/addgene:10845 ; RRID:Addgene_10845 |
| pET28a-6HIS-TEV-HALO-4x ubiquilin UBA TUBE | MRC PPU, College of Life Sciences, University of Dundee, Scotland | DU23799<br>RRID: SCR_021544 |
| psLIB U6 vector | gift from Martin Pelosse, EMBL Grenoble | Modified from Addgene #229956 |
| psBIG1aCMVCas9T2AGFP | gift from Martin Pelosse, EMBL Grenoble |  |
| ARL13B-mcherry | Addgene | <sup>67</sup> #234845 http://n2t.net/addgene:234845 ; RRID:Addgene_234845 |
| Targeting-hUBE4B-C-SD40-2xHA-P2A-mCherry_PGK-NeoR | This study |  |
| PX458 (pSpCas9(BB)-2A-GFP) | Addgene | <sup>68</sup> #48138 http://n2t.net/addgene:48138 ; RRID:Addgene_48138 |
| PX458-hUBE4B-STOP | This study |  |
| NMHCIIA-pEGFP-C1 | This study |  |
| NMHCIIB-pEGFP-C1 | This study |  |
| pcDNA5-FRT-TO-GFP | This study |  |
| pcDNA5-FRT-TO UBE4B-GFP | This study |  |

### Softwares

|  |  |  |
|---|---|---|
| Image Lab | BioRad | http://www.bio-rad.com/en-us/sku/1709690-image-lab-software RRID:SCR_014210 |
| ImageJ/Fiji | NIH, Schindelin, 2012<sup>69</sup> | https://imagej.net/ImageJ RRID:SCR_002285 |
| GraphPad Prism 9.0 | GraphPad Software, Inc | https://www.graphpad.com/features RRID:SCR_002798 |
| CiliaQ | Hansen, 2021<sup>70</sup> |  |
| BioRender | BioRender | https://biorender.com/ |
| Snapgene |  | RRID:SCR_015052 |

### Cell lines

hTERT-immortalized retinal pigmented epithelial cells (hTERT-RPE-1, RRID: CVCL_4388; ATCC (CRL-4000 ™)) were cultured in DMEM: F12 (1:1 Dulbecco Modified Eagle Medium / Nutrient Mixture F12; Gibco, #31330038) supplemented with 10% FBS (Gibco, # A5256701). All cells were maintained in a humidified incubator at 37^°^C with 5% CO_2_ and routinely passaged every 3 days. hTERT-RPE-1 Flp-In T-REx (FRT/TR) were grown under similar conditions. hTERT-RPE-1 Flp-In T-REx cells expressing GFP/ UBE4B GFP were generated by transfecting cells with pcDNA5-FRT-TO plasmids containing GFP/ UBE4B GFP. Selection was done in 400 μg/ml G418, and maintained in 200 μg /ml G418. To induce expression, cells were incubated overnight with complete media containing 1 μg/ml doxycycline. The cell lines used in this study were free from mycoplasma contamination on the basis of PCR detection.

### Generation of *Ube4b ^−/−^* RPE-1 cells by CRISPR-Cas9 mediated gene editing

Guide RNAs (gRNAs) targeting *Ube4b* were designed and synthesized (Synthego) with the following sequences-(5′ CGCCTTGCACGACTTGCTGG 3′ and 5′ ACCTGATGCACCTATTGGGG 3′). Annealed oligonucleotides were first ligated into the psLIB U6 vector (Addgene #229956) containing the U6 promoter. The resulting construct (U6_gRNA) was then amplified by PCR and subsequently cloned into the gRNA expression vector psBIG1aCMVCas9T2AGFP (a kind gift from Martin Pelosse, EMBL Grenoble) by Gibson assembly. RPE-1 cells were transfected with 2 μg Cas9-gRNA plasmid using Lipofectamine 3000 according to the manufacturer’s instructions. 24-hour post-transfection GFP positive cells were single-cell sorted into 96 well plates by fluorescence activated cell sorting (FACS). Clonal populations were expanded and screened for Ube4b deletion by PCR analysis of genomic DNA. The following primers were used for genotyping 5’ TGCCCTTTTCCCCTCATGTT 3’, 5’ CCAGGTATGAAGCTTGGGCT 3’, 5’ TGGCAGAATTGTGTTTCTGCTG 3’, 5’ TGCACCTATTGGCAAGTCGT 3’, 5’ TGGCAGAATTGTGTTTCTGCTG 3’, 5’ CCAGGTATGAAGCTTGGGCT 3’. PCR products were analysed by agarose gel electrophoresis to confirm deletion. Loss of UBE4B protein expression in candidate clones was further validated by immunofluorescence microscopy and western blotting.

### Generation of endogenously tagged UBE4B-SD40-RPE-1 cell line

Genomic sequence of human UBE4B gene locus was obtained from GRCh38 database. Sequences (1000 bp) flanking stop codon of hUBE4B were amplified from RPE-1 genomic DNA and cloned by Gibson assembly into targeting vector as left (LHA) and right (RHA) homology arms. Instead of stop codon, the following DNA sequence (for expression under endogenous hUBE4B promoter in frame with full-length UBE4B) was cloned in-between LHA and RHA: linker (GGGSGGSGSG)-SD40-2xHA-P2A-mCherry, followed by neomycin/G418 resistance cDNA under PGK promoter to allow cell selection. The Broad Institute CRISPick tool was used to design Cas9 KO gRNA (5’ TGAAAGAGCAGATTCAGGCG 3’) that can cleave genomic DNA in the vicinity of UBE4B stop codon. The gRNA was cloned into PX458 plasmid containing Cas9. To avoid the cleavage of the targeting vector, silent mutations were introduced in the LHA sequence at the position of gRNA sequence. All the plasmids were verified by full-plasmid sequencing.

For genome editing, RPE-1 cells were electroporated using the Neon transfection system (Thermo Fisher Scientific) with 2.5 μg of CRISPR/Cas9-UBE4B-sgRNA plasmid and 2.5 μg of the targeting vector. Following electroporation, cells were subjected to selection with 400 μg/mL G418 (Sigma-Aldrich) for 7 days. Individual clones were isolated by FACS sorting into 96-well plates using a benchtop cell sorter SH800S (Sony) and subsequently genotyped by PCR.

Individual single cell clones were genotyped to confirm endogenous tagging of both UBE4B alleles. To that aim, isolated genomic DNA was PCR-amplified using primers 5’ CCCAAAACACTCTTGGCCCT 3’and 5’ATGCTGCCCAGACCCATTAG 3’and NEBNext® High-Fidelity 2X PCR Master Mix (New England Biolabs). Wild-type and endogenously tagged UBE4B alleles gave rise to PCR products of 584 and 3466 bp, respectively. Biallelic tagging was confirmed by immunoblotting.

### Transient transfection of plasmids and siRNAs

Plasmids were transfected in RPE-1 cells using lipofectamine 3000 according to the manufacturer’s instructions. Briefly, the cells were seeded the day before transfection. Next day, plasmid DNA and Lipofectamine 3000 were separately diluted in Opti-MEM reduced-serum medium, combined, and incubated for 15 min at room temperature before adding dropwise to the cells. The transfected cells were incubated at 37°C, 5% CO_2_ for at least 24 hours and treated as indicated in respective experiments.

Control siRNA (sc-37007; D-001810-10-05), UBE4B siRNA (sc-45980, human; L-007202-00-0005, human), MYH9 siRNA (sc-61120, human; L-007668-00-0005, human) and MYH10 siRNA (sc-61122, human; L-023017-00-0005, human) were reverse transfected in RPE-1 cells using Lipofectamine RNAiMAX according to the manufacturer’s instructions. Briefly, the desired concentrations of siRNAs were diluted in opti-MEM and added to tissue culture plates. After 5 min, the Lipofectamine RNAiMAX, diluted in opti-MEM was added to each plate containing the diluted siRNA. The siRNA-Lipofectamine RNAiMAX complex was mixed gently and incubated for 20 min at RT. Appropriate number of RPE-1 cells, diluted in complete growth medium were then added to each plate containing the siRNA-Lipo complex and incubated at 37°C in a 5% CO_2_ incubator. 36 hours after transfection, cells were treated as indicated in the figure.

### Confocal microscopy, STED microscopy and image analysis

Cells grown on high precision No. 1.5H glass coverslips were washed 3 times with 1x PBS and fixed in 4% paraformaldehyde (PFA) for 15 minutes at room temperature. After 3 quick washes with 1x PBS to remove the fixative, cells were further washed 3 times with 1x PBS for 5 minutes each. Cells were permeabilized with 0.3% / 0.1% TritonX100 (according to manufacturer’s recommendation) in 1x PBS for 5 minutes and blocked with 3% BSA for 1 h at room temperature. Primary antibodies were diluted in antibody dilution buffer (1% BSA, 0.1% TritonX100 in 1x PBS) according to manufacturer’s recommendations and incubated overnight at 4 °C in a moist chamber. After three washes with antibody dilution buffer, for 5 minutes each, fluorescence conjugated (Alexa 488/546/647) secondary antibodies were added and incubated for 1 h at 37 °C in a moist chamber. The cells were then washed three times with 1x PBS, for 5 minutes each, followed by staining with the nuclear stain DAPI for 10 min. Finally, the cells were washed once with 1x PBS, and the coverslips were mounted using Fluoromount-G for confocal microscopy or Prolong gold antifade mountant with DAPI for STED microscopy.

Confocal images (with or without lightning) were acquired using a Leica SP8 laser-scanning confocal microscope or a stellaris microscope equipped with a 63× oil-immersion objective. For super resolution imaging, confocal and STED microscopy images were acquired with an inverted laser scanning STED microscope (Stellaris, Leica, Wetzlar) equipped with a HC PL APO 100x/1.40 Oil STED white objective (Leica, Wetzlar) and a tunable white light laser source (Leica, Wetzlar). Abberior Star ORANGE was excited at 594 nm and GFP/Alexa488 at 488 nm. The excitation laser intensity and pixel dwell time were optimized to yield an emission signal detectable in the linear detector range while minimizing photobleaching during the acquisition process. The pixel resolution was determined by the size of the individual cells that were measured, while keeping a pixel size of 18 nm with 2-fold line averaging for confocal and 8-fold for STED. The Abberior Star ORANGE and GFP/Alexa488 emission signal was acquired in the RPE1 cells in the same (lateral and axial) region of interest in STED (for Abberior Star ORANGE, STED de-excitation at 775 nm) and confocal mode (for GFP/Alexa488). The fluorescence emission signal was detected line sequentially using hybrid detectors.

STED images were post-processed using Tau-STED with time gating of 1-10 ns, τ-Background Suppression with τ-Strength of 140 and Denoise of 43.

Imaging analysis was done in Fiji/ImageJ software. Images were acquired using identical microscope settings for all experimental conditions and analyzed using the original 16-bit image files. For each cell, regions of interest (ROIs) of the same size were manually defined based on the localization of the protein of interest (near cilium base for IFT20, Rab11 and Rab8). Mean fluorescence intensity was measured within the ROI and background fluorescence was determined from adjacent regions of the same image. Background-corrected fluorescence intensity was calculated by subtracting the mean background intensity from the measured fluorescence intensity. Corrected Mean Intensity=ROI Mean Intensity−Background Mean Intensity.

Primary cilium length was measured in Fiji/ImageJ parallelly by manually tracing the ciliary axoneme or by automated CiliaQ plugin. Images were background-subtracted and segmented using identical thresholding parameters across all samples. Only fully visible, well-focused cilia were included. Automated analyses showed trends consistent with those obtained by manual quantification.

To determine colocalization between MYH10 and IFT20 images were analyzed in Fiji/ImageJ. Colocalization analysis was parallelly done using Coloc2 plugin and JACoP plugin of ImageJ. The Pearson’s correlation coefficient was calculated on a cell-by-cell basis. The cells with 1 ≥ Pearson’s coefficient ≥ 0.5 were considered for statistical analysis.

### Statistical analysis for confocal images

All experiments were independently repeated at least two to three times, as indicated in the respective figure legends. No data were excluded from analysis. Statistical analyses were performed using GraphPad Prism (v10.0; GraphPad Software). The statistical tests used for each experiment, exact P values, and sample sizes (n) are provided in the corresponding figure legends. Differences were considered statistically significant at P < 0.05.

### Live cell imaging

RPE1 cells were transiently transfected with mcherry ARL13B and MYH9 GFP for 24 hours, cells were then serum starved for 6-8 hours to induce cilium formation. Censpark 650 (100 nM) was added to the cells during the last hour of serum starvation to label mother centriole. After 1hr cells were washed 3 times with PBS followed by live imaging (with lightning) in Stellaris microscope under 37°C and 5% CO_2_.

### Western blotting

After required treatments, the harvested cells were lysed in 1x cell lysis buffer, unless otherwise stated, [50 mM Tris-HCl, pH (7.5), 150 mM NaCl, 1% Triton X-100, 0.1% SDS, benzonase (250 U/μl), 1 mM EGTA, 50 mM N-ethylmaleimide (NEM), and protease inhibitor cocktail], sonicated for 5 min and kept on ice (4°C) for 30 min with occasional vortexing every 10 minutes. After pelleting the debris, the protein concentrations in the supernatant were measured using a bicinchoninic acid assay (BCA) assay (Thermo Fisher Scientific). Equal amounts of protein were run on 4 to 20% tris glycine gradient gels (Bio-Rad), unless otherwise stated, by SDS-PAGE at 90 V for 1-2 hours and transferred onto nitrocellulose/PVDF membranes by wet transfer at 200 mA for 90 min in a cooled transfer apparatus. After the transfer, membranes were blocked with 5% milk/BSA in 1x TBS for 1 hour at RT and then incubated with primary antibodies diluted in 5% BSA in 1x TBS for overnight at 4 °C. Next day, the membranes were washed 3 times with TBS-T (1x TBS + 0.1% Tween-20) for 5 min each and then incubated with HRP conjugated secondary antibodies diluted in 5% milk in TBS for 1 h. Following 3 washes with TBS-T the membranes were imaged on Chemidoc MP imaging system (BioRad) and analyzed in Image lab software (v5.2.1).

### Myc trap immunoprecipitation

WT and UBE4B KO RPE-1 cells were transfected with a Myc-Ub expression construct. In parallel experiments, WT RPE-1 cells were co-transfected with Myc-Ub together with either WT UBE4B-GFP or the UBE4B-L1107D/M1108D-GFP mutant construct. Following the indicated treatments, cells were lysed in lysis buffer containing 10 mM Tris-HCl (pH 7.5), 150 mM NaCl, 0.5 mM EDTA, 1% Triton X-100, 50 mM N-ethylmaleimide (NEM), 1mM PMSF, and EDTA-free protease inhibitor cocktail (Roche). Cell lysates were sonicated in a water bath sonicator for 10 min and subsequently incubated on ice for 30 min with intermittent vortexing every 10 min. Lysates were clarified by centrifugation at 13,000 × g for 15 min at 4°C. Protein concentrations were determined using the BCA protein assay. For pull-down, Myc-Trap agarose beads (ChromoTek-yta 200) were washed three times with dilution buffer (10 mM Tris/Cl pH 7.5, 150 mM NaCl, 0.5 mM EDTA, 50 mM NEM) prior to use. Equal amounts of protein lysate (1 mg total protein) were incubated with the beads overnight at 4°C with end-to-end rotation. 10% of the total lysate was retained as input. The following day, beads were washed three times with wash buffer (10 mM Tris/Cl pH 7.5, 150 mM NaCl, 1% Triton X100, 0.5 mM EDTA, 50 mM NEM) and bound proteins were eluted by boiling in 2× Laemmli sample buffer at 95°C for 5 min. Eluted proteins and input samples were subsequently analyzed by SDS-PAGE and immunoblotting.

### Acetylated tubulin immunoprecipitation, sample preparation for LC-MS/MS and proteomics data analysis

1mg of whole cell lysate was pre-cleared by incubating with protein A agarose beads for 60 minutes at 4°C with rotation. Clarified lysates were subjected to overnight IP at 4 °C with anti-acetylated tubulin antibody (Cell Signaling Technology, #5335S) on a rotator. Next day 30 μl of protein A agarose bead (50% slurry) was added to the antibody bound lysates and incubated for 4 hours at 4 °C. Beads were washed 3 times with wash buffer (50 mM Tris pH 7.5, 150 mM NaCl, 1mM EDTA, 50 mM NEM, Protease inhibitor) and 3 times with 50 mM Tris, pH 7.5 only. Elution was done in 2X Laemmli buffer by heating at 95 °C for 10 minutes. Elution step was repeated twice.

Eluted proteins were reduced with dithiothreitol (56°C, 30 min, 10 mM in 50 mM HEPES, pH 8.5) and alkylated with 2-chloroacetamide (room temperature, in the dark, 30 min, 20 mM in 50 mM HEPES, pH 8.5). Samples were prepared using the SP3 protocol^71^ and trypsin (sequencing grade, Promega) was added in an enzyme to protein ratio 1:50 for overnight digestion at 37°C. Next day, peptides were recovered in HEPES buffer by collecting supernatant on magnet and combining with second elution wash of beads with HEPES buffer.

Up to 10 µg of peptides were labeled using TMT10plex™ reagent as previously described^72^. Briefly, 0.8 mg of TMT reagent was dissolved in 45 µL of 100% acetonitrile. Subsequently, 4 µL of this solution was added to each peptide sample, followed by incubation at room temperature for 1 hour. The labeling reaction was quenched by adding 4 µL of a 5% aqueous hydroxylamine solution and incubating for an additional 15 minutes at room temperature. Labeled samples were then combined for multiplexing, desalted using an Oasis® HLB µElution Plate (Waters) according to the manufacturer’s instructions, and dried by vacuum centrifugation.

Offline high-pH reversed-phase fractionation^73^ was carried out using an Agilent 1200 Infinity high-performance liquid chromatography (HPLC) system, equipped with a Gemini C18 analytical column (3 μm particle size, 110 Å pore size, dimensions 100 x 1.0 mm, Phenomenex) and a Gemini C18 SecurityGuard pre-column cartridge (4 x 2.0 mm, Phenomenex). The mobile phases consisted of 20 mM ammonium formate adjusted to pH 10.0 (Buffer A) and 100% acetonitrile (Buffer B). The peptides were separated at a flow rate of 0.1 mL/min using the following linear gradient: 100% Buffer A for 2 minutes, ramping to 35% Buffer B over 59 minutes, increasing rapidly to 85% Buffer B within 1 minute, and holding at 85% Buffer B for an additional 15 minutes. Subsequently, the column was returned to 100% Buffer A and re-equilibrated for 13 minutes. During the LC separation, 48 fractions were collected. These were pooled into six fractions by combining every sixth fraction. The pooled fractions were then dried using vacuum centrifugation.

An UltiMate 3000 RSLCnano LC system (Thermo Fisher Scientific) equipped with a trapping cartridge (µ-Precolumn C18 PepMap™ 100, 300 µm i.d. × 5 mm, 5 µm particle size, 100 Å pore size; Thermo Fisher Scientific) and an analytical column (nanoEase™ M/Z HSS T3, 75 µm i.d. × 250 mm, 1.8 µm particle size, 100 Å pore size; Waters) was used. Samples were trapped at a constant flow rate of 30 µL/min using 0.05% trifluoroacetic acid (TFA) in water for 6 minutes. After switching in-line with the analytical column, which was pre-equilibrated with solvent A (3% dimethyl sulfoxide [DMSO], 0.1% formic acid in water), the peptides were eluted at a constant flow rate of 0.3 µL/min using a gradient of increasing solvent B concentration (3% DMSO, 0.1% formic acid in acetonitrile).

Peptides were introduced into a Q Exactive™ Plus mass spectrometer (Thermo Fisher Scientific) via a Pico-Tip emitter (360 µm OD × 20 µm ID; 10 µm tip, CoAnn Technologies) using an applied spray voltage of 2.2 kV. The capillary temperature was maintained at 275 °C. Full MS scans were acquired in profile mode over an m/z range of 375-1,200, with a resolution of 70,000 at m/z 200 in the Orbitrap. The maximum injection time was set to 250 ms, and the AGC target limit was set to 3E6. The instrument was operated in data-dependent acquisition (DDA) mode, with MS/MS scans acquired in the Orbitrap at a resolution of 35,000. The maximum injection time was set to 120 ms, with an AGC target of 2E5. Fragmentation was performed using higher-energy collisional dissociation (HCD) with a normalized collision energy of 32%, and MS2 spectra were acquired in profile mode. The quadrupole isolation window was set to 0.7 m/z, and dynamic exclusion was enabled with a duration of 30 seconds. The peptide match algorithm was set to ‘preferred’ and charge exclusion ‘unassigned’. Only precursor ions with charge states 2-4 were selected for fragmentation.

IsobarQuant^68^ and Mascot (v2.2.07) were used to process the acquired data, which was searched against a Uniprot Homo sapiens proteome database (UP000005640) containing common contaminants and reversed sequences. The following modifications were included into the search parameters: Carbamidomethyl (C) (fixed modification), Acetyl (Protein N-term), Oxidation (M) and TMT10 (N-term), TMT10 (K) and GlyGly (K) (variable modifications). For the full scan (MS1) a mass error tolerance of 10 ppm and for MS/MS (MS2) spectra of 0.02 Da was set. Further parameters were set: Trypsin as protease with an allowance of maximum two missed cleavages: a minimum peptide length of seven amino acids; at least two unique peptides were required for a protein identification. The false discovery rate on peptide and protein level was set to 0.01.

For the proteomics data analysis the raw output files of IsobarQuant^74^ (protein.txt files) were processed using the R programming environment (ISBN 3-900051-07-0). Initial data processing included filtering out contaminants and reverse proteins. Only proteins quantified with at least 2 unique peptides (qupm >= 2) were considered for further analysis. 1987 proteins passed the quality control filters. Abundance values (’signal_sum’ columns) were log2-transformed and assembled into a Bioconductor SummarizedExperiment object for downstream analysis. Infinite values resulting from log2 transformation of zero values were set to NA. In order to correct for technical variability, batch effects were removed using the ‘removeBatchEffect’ function of the limma package^75^ on the log2 transformed raw TMT reporter ion intensities (’signal_sum’ columns). Subsequently, normalization was performed using the ‘normalizeVSN’ function of the limma package (VSN - variance stabilization normalization^76^). For visualization, proteins abundances were normalized to the control condition by dividing by the median of control replicates (’ctrl’ column). These control ratios were used for clustering and heatmap display. Differential expression analysis was performed using the moderated t-test provided by the limma package^75^. The model accounted for replicate information by including it as a factor in the design matrix passed to the ‘lmFit’ function.

### TUBE pulldown, sample preparation for LC-MS/MS, and proteomics data analysis

Tandem ubiquitin-binding entities (TUBEs) were purified from E. coli expressing pET28a-6×His-TEV-Halo-TR-TUBE using TALON affinity resin. Purified TUBE protein (100 ng) was immobilized on HaloLink™ resin (Promega) by overnight incubation at 4°C with end-to-end rotation. The beads were subsequently washed twice before incubation with 2 mg of whole cell lysate overnight at 4°C. Following incubation, beads were washed three times with wash buffer (50 mM Tris, pH 7.5, 0.5M NaCl, 1 mM EDTA, 50 mM NEM, 1% Triton X 100, Protease inhibitor) and twice with 50 mM Tris, pH 7.5, 50 mM NEM. Bound proteins were eluted twice by heating in 2× Laemmli sample buffer at 95°C for 5 min.

Protein samples were subjected to the SP3 protocol^71^ conducted on the Kingfisher Apex™ platform (Thermo Fisher). For digestion, trypsin was used in a 1:20 ratio (protease: protein) in 50 mM N-2-hydroxyethylpiperazine-N-2-ethanesulfonic acid (HEPES) supplemented with 5 mM Tris(2-carboxyethyl) phosphine hydrochloride (TCEP) and 20 mM 2-chloroacetamide (CAA). Digestion was carried out for 5 hours at 37°C.

Up to 10 µg of peptides were labeled using TMT6plex™ reagent as previously described^72^. Briefly, 0.8 mg of TMT reagent was dissolved in 45 µL of 100% acetonitrile. Subsequently, 4 µL of this solution was added to each peptide sample, followed by incubation at room temperature for 1 hour. The labeling reaction was quenched by adding 4 µL of a 5% aqueous hydroxylamine solution and incubating for an additional 15 minutes at room temperature. Labeled samples were then combined for multiplexing, desalted using an Oasis® HLB µElution Plate (Waters) according to the manufacturer’s instructions, and dried by vacuum centrifugation.

Offline high-pH reversed-phase fractionation^73^ was carried out using an Agilent 1200 Infinity high-performance liquid chromatography (HPLC) system, equipped with a Gemini C18 analytical column (3 μm particle size, 110 Å pore size, dimensions 100 x 1.0 mm, Phenomenex) and a Gemini C18 Security Guard pre-column cartridge (4 x 2.0 mm, Phenomenex). The mobile phases consisted of 20 mM ammonium formate adjusted to pH 10.0 (Buffer A) and 100% acetonitrile (Buffer B). The peptides were separated at a flow rate of 0.1 mL/min using the following linear gradient: 100% Buffer A for 2 minutes, ramping to 35% Buffer B over 59 minutes, increasing rapidly to 85% Buffer B within 1 minute, and holding at 85% Buffer B for an additional 15 minutes. Subsequently, the column was returned to 100% Buffer A and re-equilibrated for 13 minutes. During the LC separation, 48 fractions were collected. These were pooled into six fractions by combining every sixth fraction. The pooled fractions were then dried using vacuum centrifugation.

An UltiMate 3000 RSLCnano LC system (Thermo Fisher Scientific) equipped with a trapping cartridge (µ-Precolumn C18 PepMap™ 100, 300 µm i.d. × 5 mm, 5 µm particle size, 100 Å pore size; Thermo Fisher Scientific) and an analytical column (nanoEase™ M/Z HSS T3, 75 µm i.d. × 250 mm, 1.8 µm particle size, 100 Å pore size; Waters) was used. Samples were trapped at a constant flow rate of 30 µL/min using 0.05% trifluoroacetic acid (TFA) in water for 6 minutes. After switching in-line with the analytical column, which was pre-equilibrated with solvent A (3% dimethyl sulfoxide [DMSO], 0.1% formic acid in water), the peptides were eluted at a constant flow rate of 0.3 µL/min using a gradient of increasing solvent B concentration (3% DMSO, 0.1% formic acid in acetonitrile).

Peptides were introduced into an Orbitrap Fusion™ Lumos™ Tribrid™ mass spectrometer (Thermo Fisher Scientific) via a Pico-Tip emitter (360 µm OD × 20 µm ID; 10 µm tip, CoAnn Technologies) using an applied spray voltage of 2.4 kV. The capillary temperature was maintained at 275 °C. Full MS (MS1) scans were acquired in profile mode over an m/z range of 375–1,500, with a resolution of 60,000 at m/z 200 in the Orbitrap. The maximum injection time was set to 50 ms, the AGC target limit was set to ‘standard’. The instrument was operated in data-dependent acquisition (DDA) mode, with MS/MS scans acquired in the Orbitrap at a resolution of 15,000. The maximum injection time was set to 54 ms, with an AGC target limit of 200%. Fragmentation was performed using higher-energy collisional dissociation (HCD) with a normalized collision energy of 36%. MS2 spectra were acquired in profile mode. The quadrupole isolation window was set to 0.7 m/z, and dynamic exclusion was enabled with a duration of 60 seconds. Only precursor ions with charge states 2–7 were included for fragmentation.

Raw files were converted to mzML format using MSConvert from ProteoWizard, using peak picking, 64-bit encoding and zlib compression, and filtering for the 1000 most intense peaks. Files were then searched using MSFragger (v4.0) in FragPipe (21.1) against FASTA database UP000005640_HomoSapiens_ID9606_20594entries_26102022_dl11012023 containing common contaminants and reversed sequences. The following modifications were included into the search parameters: Carbamidomethylation (C, 57.0215), TMT (K, 229.1629) as fixed modifications; Oxidation (M, 15.9949), Acetylation (protein N-terminus, 42.0106), TMT (peptide N-terminus, 229.1629) as variable modifications. For the full scan (MS1) a mass error tolerance of 20 PPM and for MS/MS (MS2) spectra of 20 PPM was set. For protein digestion, ‘stricttrypsin’ was used as protease with an allowance of maximum 2 missed cleavages requiring a minimum peptide length of 7 amino acids. The false discovery rate on peptide and protein level was set to 0.01. The standard settings of the FragPipe workflow ‘TMT10’ were used. The following modifications were made: msfragger.misc.fragger.precursor-charge-hi: 6, msfragger.use_topN_peaks: 300, tmtintegrator.allow_unlabeled: true, tmtintegrator.channel_num: TMT-6, tmtintegrator.extraction_tool: Philosopher, msfragger.table.var-mods.S.229.1629: NA.

The raw output files of FragPipe (protein.tsv files) were processed using the R programming language (ISBN 3-900051-07-0). Contaminants and reverse proteins were filtered out and only proteins that were quantified with at least 2 razor peptides (Razor.Peptides >= 2) were considered for the analysis. 1131 and 1169 proteins passed the quality control filters. Log2 transformed raw TMT reporter ion intensities (’channel’ columns) were first cleaned for batch effects using the ‘removeBatchEffect’ function of the limma package^75^ and further normalized using the ‘normalizeVSN’ function of the limma package (VSN - variance stabilization normalization^76^). Proteins were tested for differential expression using a moderated t-test by applying the limma package (’lmFit’ and ‘eBayes’ functions). The replicate information was added as a factor in the design matrix given as an argument to the ‘lmFit’ function of limma. A protein was annotated as a hit with a false discovery rate (fdr) smaller than 0.05 and an absolute fold-change of greater than 2 and as a candidate with a fdr below 0.2 and an absolute fold-change of at least 1.5^77^.

### diGly Proteomics: Sample preparation, LC-MS, data processing and data analysis

Frozen cell pellets were lysed in lysis buffer (1% SDC in 100mM Tris/HCl, pH 8.5, 50 mM NEM) by repeated aspiration and boiling for 5 min at 95 °C. Then the lysates were sonicated in a water bath for 5 minutes ON 5 minutes OFF for 15 cycles. The lysates were cleared by centrifugation at 20,000 x g for 15 min and supernatants were transferred into a new tube. Protein concentrations were estimated by Bradford assay. CAA and TCEP were added to a final concentration of 10 and 40 mM, respectively and the samples were incubated for 5 min at 45 °C for protein reduction and alkylation. The samples were then digested overnight at 37 °C using trypsin (1:100 w/w enzyme/protein) and LysC (1:50 w/w enzyme/protein). Digestion was quenched with TFA (final conc of TFA 1%) and the samples were left on ice for 15 min. The acidified peptide solutions were centrifuged for 15 min at 1,000 x g at room temperature to remove the precipitate. The peptide-containing supernatant was transferred into a new tube without dislodging the precipitated material. Purification of peptides was performed at room temperature on 500mg to 1gm Sep-Pak columns. The resins were activated with 5 ml Methanol followed by wash with 80%ACN, 0.1% TFA. The resins were then equillibrated 3 times with 0.1% TFA. The samples were then loaded on the resins. After sample binding, the resins were washed 3 times with 0.1% TFA. Finally, the resins were completely dried, and the peptides were eluted 3 times with 60%ACN. The speed vac dried samples were stored at −80 °C until enrichment.

For DiGly peptide enrichment PTMScan® Ubiquitin Remnant Motif (K-ε-GG) Kit (CST, Cat. No. 5562) were used. The tube containing lyophilized peptides were centrifuged for 5 minutes at 2,000 x g at room temperature to collect all material. Lyophilized peptides were resuspended in immunoaffinity purification buffer (IAP) (50 mM MOPS, pH 7.2, 10 mM Na2HPO4, 50 mM NaCl) and sonicated for 2.5 min. Peptide concentration was estimated by microBCA assay. The vial of antibody-bead slurry was centrifuged at 2,000 x g for 30 sec to remove all buffer from the beads. The antibody beads were washed four times with 1 ml of 1X PBS. The beads were resuspended in 1X IAP buffer. 1/8 of a vial of antibody beads and 1 mg of peptide material were used for diGly peptide enrichments. For this, peptides were added to antibody beads and the volume was adjusted to 1 ml with IAP buffer. After 2 h of incubation at 4 °C on a rotator, beads were washed twice with cold IAP and five times with cold ddH2O. Elution was done by adding 55 μl of 0.15% TFA added to the beads, tapping the bottom of the tube several times, and let stand at room temperature for 10 min, mixing gently every 2-3 min followed by centrifugation for 30 sec at 2,000 x g in a microcentrifuge and supernatant was transferred to a new tube. Then 50 μl of 0.15% TFA to the beads, and the centrifugation/elution steps were repeated. Both eluents were combined in the same tube. Peptides were added to the stage tip-(SDB RPS two 14G plugs) followed by centrifugation at 3500xg for 5 minutes. 200ul Isopropanol/1% TFA was added and centrifuged at 3500xg for 5 minutes. 200 ul 2%ACN, 0.2%TFA in water was added and centrifuged at 3500xg for 5 minutes. Peptide elution was done into a new tube using 80%ACN/1.25% ammonia by centrifugation at 3500xg for 5 minutes. The elution process was repeated twice. The peptides were dried in speed vac and stored at −80 °C until LC-MS analysis.

DiGly-enriched peptide samples were analyzed by nanoLC–DIA–MS/MS using a Vanquish Neo liquid chromatography system coupled online to an Orbitrap Ascend Tribrid mass spectrometer (Thermo Fisher Scientific, Bremen, Germany). Peptides were separated on a 35 cm × 75 µm inner-diameter analytical column packed in-house with 1.9 µm particles (Dr. Maisch), maintained at 40 °C in a column oven. Chromatographic separation was performed over a 145 min gradient at a flow rate of 0.300 µl min⁻¹. The gradient increased from 0% to 8% solvent B over 12 min, to 30% B at 110 min, to 45% B at 125 min and to 70% B at 130 min, followed by column washing and re-equilibration until 145 min. DIA data were acquired in positive-ion mode with two DIA acquisition strategies. For both methods, user-defined variable DIA isolation windows were applied, with narrower windows in densely populated precursor regions and wider windows at higher m/z ranges. Method V1 was applied as a high-coverage acquisition method, with MS1 and DIA scans acquired at Orbitrap resolutions of 120,000 and 30,000, respectively, over an m/z range of 300-1200 using a variable-window DIA scheme. Method V9 was optimized for increased chromatographic sampling and quantitative precision, using MS1 and DIA resolutions of 45,000 and 15,000, respectively, over an m/z range of 300-1200 with a faster DIA window scheme. This optimization increased the median number of data points across chromatographic peaks from approximately 6 with V1 to approximately 11 with V9. Lock-mass correction was used, with a setting at m/z 445.12003.

Raw data were processed in Spectronaut (version 20, Biognosys) using a directDIA+ workflow. Spectra were searched with Trypsin/P specificity, allowing up to two missed cleavages and peptide lengths of 7-52 amino acids. Carbamidomethylation of cysteine was set as a fixed modification, whereas GlyGly modification of lysine and oxidation of methionine were set as variable modifications, with a maximum of two variable modifications per peptide. PSM, peptide and protein group false-discovery rates were controlled at 1%. Quantification was performed at the MS2 level using fragment-ion peak areas, with cross-run normalization, interference correction and background-noise removal enabled. DiGly-modified peptides were retained using a GlyGly(K)-specific modification filter, and PTM localization was enabled with a localization probability cut-off of 0.75. The output results were used for downstream data analysis in Python.

## References

1. Banerjee, D. S. & Banerjee, S. Design principles and feedback mechanisms in organelle size control. Current Opinion in Cell Biology vol. 95 Preprint at 10.1016/j.ceb.2025.102533 (2025).

2. Marshall, W. F. Size control in dynamic organelles. Trends Cell Biol. 12, 414–419 (2002).

3. Chan, Y.-H. M. & Marshall, W. F. Scaling properties of cell and organelle size. Organogenesis 6, 88–96 (2010).

4. Banerjee, D. S. & Banerjee, S. Size regulation of multiple organelles competing for a limiting subunit pool. PLoS Comput. Biol. 18, e1010253 (2022).

5. Marshall, W. F., Qin, H., Brenni, M. R. & Rosenbaum, J. L. Flagellar Length Control System: Testing a Simple Model Based on Intraflagellar Transport and Turnover. Mol. Biol. Cell 16, 270–278 (2005).

6. Hildebrandt, F., Benzing, T. & Katsanis, N. Ciliopathies. New England Journal of Medicine 364, 1533–1543 (2011).

7. Carotenuto, P., Gradilone, S. A. & Franco, B. Cilia and Cancer: From Molecular Genetics to Therapeutic Strategies. Genes (Basel). 14, 1428 (2023).

8. Ishikawa, H. & Marshall, W. F. Ciliogenesis: building the cell’s antenna. Nat. Rev. Mol. Cell Biol. 12, 222–234 (2011).

9. Kozminski, K. G., Johnson, K. A., Forscher, P. & Rosenbaum, J. L. A motility in the eukaryotic flagellum unrelated to flagellar beating. Proceedings of the National Academy of Sciences 90, 5519–5523 (1993).

10. Kozminski, K. G., Beech, P. L. & Rosenbaum, J. L. The Chlamydomonas kinesin-like protein FLA10 is involved in motility associated with the flagellar membrane. J. Cell Biol. 131, 1517–1527 (1995).

11. Cole, D. G., et al. *Chlamydomonas* Kinesin-II–dependent Intraflagellar Transport (IFT): IFT Particles Contain Proteins Required for Ciliary Assembly in *Caenorhabditis elegans* Sensory Neurons. J. Cell Biol. 141, 993–1008 (1998).

12. Pazour, G. J., Wilkerson, C. G. & Witman, G. B. A Dynein Light Chain Is Essential for the Retrograde Particle Movement of Intraflagellar Transport (IFT). J. Cell Biol. 141, 979– 992 (1998).

13. Perrone, C. A. et al. A Novel Dynein Light Intermediate Chain Colocalizes with the Retrograde Motor for Intraflagellar Transport at Sites of Axoneme Assembly in *Chlamydomonas* and Mammalian Cells. Mol. Biol. Cell 14, 2041–2056 (2003).

14. Hou, Y., Pazour, G. J. & Witman, G. B. A Dynein Light Intermediate Chain, D1bLIC, Is Required for Retrograde Intraflagellar Transport. Mol. Biol. Cell 15, 4382–4394 (2004).

15. Craft, J. M., Harris, J. A., Hyman, S., Kner, P. & Lechtreck, K. F. Tubulin transport by IFT is upregulated during ciliary growth by a cilium-autonomous mechanism. Journal of Cell Biology 208, 223–237 (2015).

16. Engel, B. D., Ludington, W. B. & Marshall, W. F. Intraflagellar transport particle size scales inversely with flagellar length: revisiting the balance-point length control model. Journal of Cell Biology 187, 81–89 (2009).

17. Sorokin, S. CENTRIOLES AND THE FORMATION OF RUDIMENTARY CILIA BY FIBROBLASTS AND SMOOTH MUSCLE CELLS. J. Cell Biol. 15, 363–377 (1962).

18. Nachury, M. V. et al. A Core Complex of BBS Proteins Cooperates with the GTPase Rab8 to Promote Ciliary Membrane Biogenesis. Cell 129, 1201–1213 (2007).

19. Knödler, A. et al. Coordination of Rab8 and Rab11 in primary ciliogenesis. Proceedings of the National Academy of Sciences 107, 6346–6351 (2010).

20. Yoshimura, S., Egerer, J., Fuchs, E., Haas, A. K. & Barr, F. A. Functional dissection of Rab GTPases involved in primary cilium formation. J. Cell Biol. 178, 363–369 (2007).

21. Westlake, C. J. et al. Primary cilia membrane assembly is initiated by Rab11 and transport protein particle II (TRAPPII) complex-dependent trafficking of Rabin8 to the centrosome. Proceedings of the National Academy of Sciences 108, 2759–2764 (2011).

22. Lu, Q. et al. Early steps in primary cilium assembly require EHD1/EHD3-dependent ciliary vesicle formation. Nat. Cell Biol. 17, 228–240 (2015).

23. Wu, C.-T., Chen, H.-Y. & Tang, T. K. Myosin-Va is required for preciliary vesicle transportation to the mother centriole during ciliogenesis. Nat. Cell Biol. 20, 175–185 (2018).

24. Spalluto, C., Wilson, D. I. & Hearn, T. Evidence for reciliation of RPE1 cells in late G1 phase, and ciliary localisation of cyclin B1. FEBS Open Bio 3, 334–340 (2013).

25. Koegl, M. et al. A Novel Ubiquitination Factor, E4, Is Involved in Multiubiquitin Chain Assembly. Cell 96, 635–644 (1999).

26. Ishikawa, H., Thompson, J., Yates, J. R. & Marshall, W. F. Proteomic Analysis of Mammalian Primary Cilia. Current Biology 22, 414–419 (2012).

27. Mick, D. U. et al. Proteomics of Primary Cilia by Proximity Labeling. Dev. Cell 35, 497– 512 (2015).

28. Tam, L.-W., Ranum, P. T. & Lefebvre, P. A. CDKL5 regulates flagellar length and localizes to the base of the flagella in *Chlamydomonas*. Mol. Biol. Cell 24, 588–600 (2013).

29. Luo, M. et al. The Phosphorylation State of an Aurora-Like Kinase Marks the Length of Growing Flagella in Chlamydomonas. Current Biology 21, 586–591 (2011).

30. Mercer, J. A. M. et al. Continuous evolution of compact protein degradation tags regulated by selective molecular glues. Science (1979). 383, (2024).

31. Rosenbaum, J. L. & Witman, G. B. Intraflagellar transport. Nat. Rev. Mol. Cell Biol. 3, 813–825 (2002).

32. Lacey, S. E. & Pigino, G. The intraflagellar transport cycle. Nat. Rev. Mol. Cell Biol. 26, 175–192 (2025).

33. Mukhopadhyay, S. et al. The Ciliary G-Protein-Coupled Receptor Gpr161 Negatively Regulates the Sonic Hedgehog Pathway via cAMP Signaling. Cell 152, 210–223 (2013).

34. Shida, T., Cueva, J. G., Xu, Z., Goodman, M. B. & Nachury, M. V. The major α-tubulin K40 acetyltransferase αTAT1 promotes rapid ciliogenesis and efficient mechanosensation. Proceedings of the National Academy of Sciences 107, 21517–21522 (2010).

35. Follit, J. A., Tuft, R. A., Fogarty, K. E. & Pazour, G. J. The Intraflagellar Transport Protein IFT20 Is Associated with the Golgi Complex and Is Required for Cilia Assembly. Mol. Biol. Cell 17, 3781–3792 (2006).

36. Wang, W. et al. Coordination of IFT20 With Other IFT Components Is Required for Ciliogenesis. J. Clin. Lab. Anal. 39, (2025).

37. Ma, X. et al. Ablation of Nonmuscle Myosin II-B and II-C Reveals a Role for Nonmuscle Myosin II in Cardiac Myocyte Karyokinesis. Mol. Biol. Cell 21, 3952–3962 (2010).

38. Wang, A., Ma, X., Conti, M. A. & Adelstein, R. S. Distinct and redundant roles of the non-muscle myosin II isoforms and functional domains. Biochem. Soc. Trans. 39, 1131–1135 (2011).

39. Kim, J. et al. Functional genomic screen for modulators of ciliogenesis and cilium length. Nature 464, 1048–1051 (2010).

40. Rao, Y., Hao, R., Wang, B. & Yao, T.-P. A Mec17-Myosin II Effector Axis Coordinates Microtubule Acetylation and Actin Dynamics to Control Primary Cilium Biogenesis. PLoS One 9, e114087 (2014).

41. Hong, H., Kim, J. & Kim, J. Myosin heavy chain 10 (MYH10) is required for centriole migration during the biogenesis of primary cilia. Biochem. Biophys. Res. Commun. 461, 180–185 (2015).

42. Holtz, A. M. et al. Heterozygous variants in MYH10 associated with neurodevelopmental disorders and congenital anomalies with evidence for primary cilia-dependent defects in Hedgehog signaling. Genetics in Medicine 24, 2065–2078 (2022).

43. Even-Ram, S. et al. Myosin IIA regulates cell motility and actomyosin–microtubule crosstalk. Nat. Cell Biol. 9, 299–309 (2007).

44. Rusterholz, T. D. S., Hofmann, C. & Bachmann-Gagescu, R. Insights Gained From Zebrafish Models for the Ciliopathy Joubert Syndrome. Front. Genet. 13, (2022).

45. Liu, J., Xie, H., Wu, M., Hu, Y. & Kang, Y. The role of cilia during organogenesis in zebrafish. Open Biol. 13, (2023).

46. Zhang, H. et al. A transgenic zebrafish for *in vivo* visualization of cilia. Open Biol. 12, (2022).

47. Forrest, K., Barricella, A. C., Pohar, S. A., Hinman, A. M. & Amack, J. D. Understanding laterality disorders and the left-right organizer: Insights from zebrafish. Front. Cell Dev. Biol. 10, (2022).

48. Amack, J. D. & Yost, H. J. The T Box Transcription Factor No Tail in Ciliated Cells Controls Zebrafish Left-Right Asymmetry. Current Biology 14, 685–690 (2004).

49. Essner, J. J., Amack, J. D., Nyholm, M. K., Harris, E. B. & Yost, H. J. Kupffer’s vesicle is a ciliated organ of asymmetry in the zebrafish embryo that initiates left-right development of the brain, heart and gut. Development 132, 1247–1260 (2005).

50. Gokey, J. J., Ji, Y., Tay, H. G., Litts, B. & Amack, J. D. Kupffer’s vesicle size threshold for robust left–right patterning of the zebrafish embryo. Developmental Dynamics 245, 22–33 (2016).

51. Nonaka, S. et al. Randomization of Left–Right Asymmetry due to Loss of Nodal Cilia Generating Leftward Flow of Extraembryonic Fluid in Mice Lacking KIF3B Motor Protein. Cell 95, 829–837 (1998).

52. Nonaka, S., Shiratori, H., Saijoh, Y. & Hamada, H. Determination of left–right patterning of the mouse embryo by artificial nodal flow. Nature 418, 96–99 (2002).

53. Pintado, P. et al. Dynamics of cilia length in left–right development. R. Soc. Open Sci. 4, 161102 (2017).

54. Sampaio, P. et al. Left-Right Organizer Flow Dynamics: How Much Cilia Activity Reliably Yields Laterality? Dev. Cell 29, 716–728 (2014).

55. Yuan, S. et al. Target-of-rapamycin complex 1 (Torc1) signaling modulates cilia size and function through protein synthesis regulation. Proceedings of the National Academy of Sciences 109, 2021–2026 (2012).

56. Hoppe, T. et al. Regulation of the Myosin-Directed Chaperone UNC-45 by a Novel E3/E4-Multiubiquitylation Complex in C. elegans. Cell 118, 337–349 (2004).

57. Hellerschmied, D. et al. UFD-2 is an adaptor-assisted E3 ligase targeting unfolded proteins. Nat. Commun. 9, 484 (2018).

58. Simons, M. et al. Human nonmuscle myosin heavy chains are encoded by two genes located on different chromosomes. Circ. Res. 69, 530–539 (1991).

59. Burridge, K. & Bray, D. Purification and structural analysis of myosins from brain and other non-muscle tissues. J. Mol. Biol. 99, 1–14 (1975).

60. Melli, L. et al. Bipolar filaments of human nonmuscle myosin 2-A and 2-B have distinct motile and mechanical properties. Elife 7, (2018).

61. Vitriol, E. A. et al. Non-muscle myosin 2 filaments are processive in cells. Preprint at 10.1101/2023.02.24.529920 (2023).

62. Farina, F. et al. Local actin nucleation tunes centrosomal microtubule nucleation during passage through mitosis. EMBO J. 38, EMBJ201899843 (2019).

63. Kaneko-Oshikawa, C. et al. Mammalian E4 Is Required for Cardiac Development and Maintenance of the Nervous System. Mol. Cell. Biol. 25, 10953–10964 (2005).

64. Wu, H. & Leng, R. P. UBE4B, a ubiquitin chain assembly factor, is required for MDM2-mediated p53 polyubiquitination and degradation. Cell Cycle 10, 1912–1915 (2011).

65. Hülsmann, J. et al. AP-SWATH Reveals Direct Involvement of VCP/p97 in Integrated Stress Response Signaling Through Facilitating CReP/PPP1R15B Degradation. Molecular & Cellular Proteomics 17, 1295–1307 (2018).

66. Wei, Q. & Adelstein, R. S. Conditional Expression of a Truncated Fragment of Nonmuscle Myosin II-A Alters Cell Shape but Not Cytokinesis in HeLa Cells. Mol. Biol. Cell 11, 3617–3627 (2000).

67. Madugula, V. & Lu, L. A ternary complex comprising transportin1, Rab8 and the ciliary targeting signal directs proteins to ciliary membranes. J. Cell Sci. 129, 3922–3934 (2016).

68. Ran, F. A. et al. Genome engineering using the CRISPR-Cas9 system. Nat. Protoc. 8, 2281–2308 (2013).

69. Schindelin, J. et al. Fiji: an open-source platform for biological-image analysis. Nat. Methods 9, 676–682 (2012).

70. Hansen, J. N., Rassmann, S., Stüven, B., Jurisch-Yaksi, N. & Wachten, D. CiliaQ: a simple, open-source software for automated quantification of ciliary morphology and fluorescence in 2D, 3D, and 4D images. The European Physical Journal *E* 44, 18 (2021).

71. Hughes, C. S. et al. Ultrasensitive proteome analysis using paramagnetic bead technology. Mol. Syst. Biol. 10, MSB145625 (2014).

72. Dayon, L. et al. Relative Quantification of Proteins in Human Cerebrospinal Fluids by MS/MS Using 6-Plex Isobaric Tags. Anal. Chem. 80, 2921–2931 (2008).

73. Yang, F., Shen, Y., Camp, D. G. & Smith, R. D. High-pH reversed-phase chromatography with fraction concatenation for 2D proteomic analysis. Expert Rev. Proteomics 9, 129–134 (2012).

74. Franken, H. et al. Thermal proteome profiling for unbiased identification of direct and indirect drug targets using multiplexed quantitative mass spectrometry. Nat. Protoc. 10, 1567–1593 (2015).

75. Ritchie, M. E. et al. limma powers differential expression analyses for RNA-sequencing and microarray studies. Nucleic Acids Res. 43, e47–e47 (2015).

76. Huber, W., von Heydebreck, A., Sültmann, H., Poustka, A. & Vingron, M. Variance stabilization applied to microarray data calibration and to the quantification of differential expression. Bioinformatics 18, S96–S104 (2002).

77. Strimmer, K. fdrtool: a versatile R package for estimating local and tail area-based false discovery rates. Bioinformatics 24, 1461–1462 (2008).

78. Chung, W. S., Shin, C. H. & Stainier, D. Y. R. Bmp2 Signaling Regulates the Hepatic versus Pancreatic Fate Decision. Dev. Cell 15, 738–748 (2008).

79. Huang, C. J., Tu, C. T., Hsiao, C. Der, Hsieh, F. J. & Tsai, H. J. Germ-line transmission of a myocardium-specific GFP transgene reveals critical regulatory elements in the cardiac myosin light chain 2 promoter of zebrafish. Developmental Dynamics 228, 30–40 (2003).

80. Moreno-Mateos, M. A. et al. CRISPRscan: designing highly efficient sgRNAs for CRISPR-Cas9 targeting in vivo. Nat. Methods 12, 982–988 (2015).

81. El-Brolosy, M. A. et al. Genetic compensation triggered by mutant mRNA degradation. Nature 568, 193–197 (2019).

