## Supplementary Figures for "Ubiquitination of non-muscle myosins restricts pre-ciliary vesicle transport to determine cilium size"

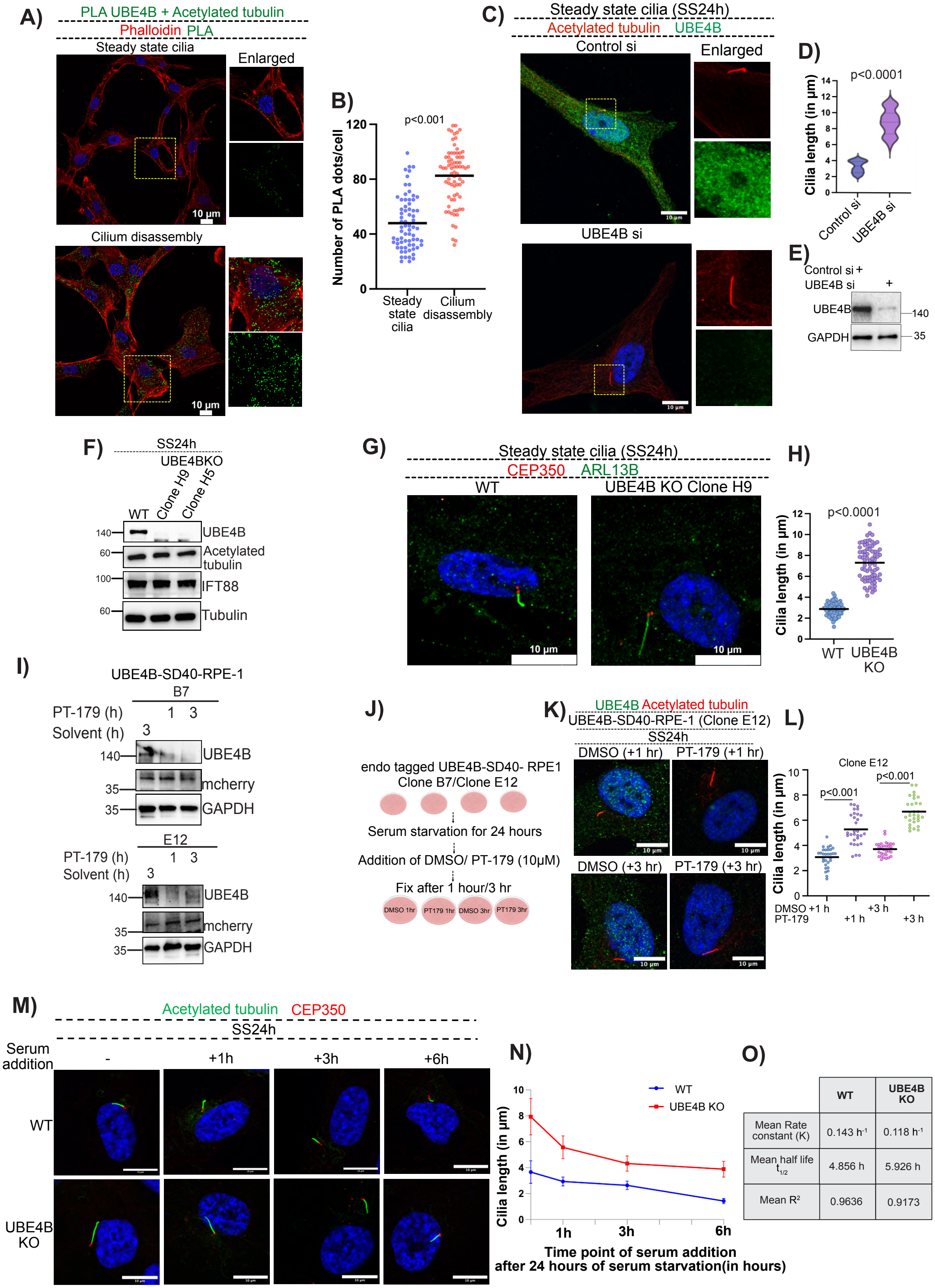


O)

| | WT | UBE4B KO |
|---|---|---|
| Mean Rate constant (K) | 0.143 $h^{-1}$ | 0.118 $h^{-1}$ |
| Mean half life $t_{1/2}$ | 4.856 h | 5.926 h |
| Mean $R^2$ | 0.9636 | 0.9173 |

**Supplementary figure 1**

### Supplementary figure 1

**A-B, A)** Confocal microscopy showing proximity ligation assay (PLA) in WT RPE-1 cells using antibodies against UBE4B and acetylated tubulin under steady-state (SS24h) and cilium disassembly (SS24h + 3 h serum) conditions. Representative confocal images are shown (red, phalloidin; green, PLA). Insets show enlarged views of merged and PLA channel from yellow box-marked region. Scale bars, 10 μm. **B)** Graph quantifies the number of PLA puncta per cell under each condition from n=2 independent biological replicates. Statistical significance was determined by unpaired t test (exact p values indicated).

**C-E, C)** Confocal microscopy of WT RPE-1 cells reverse-transfected with control siRNA or UBE4B siRNA (30 nM) followed by serum starvation for 24 hours. Cells were fixed and stained for acetylated tubulin (red) and UBE4B (green). Insets show enlarged views of the individual channels from the yellow box marked region. Scale bars, 10 μm. **D)** Graph showing quantification of cilia length in control and UBE4B knockdown conditions from n=2 independent biological replicates. Statistical significance was determined by unpaired t test. **E)** Immunoblot showing efficient depletion of UBE4B upon UBE4B siRNA treatment.

**F)** Immunoblot confirming loss of UBE4B expression in KO clones H5 and H9 compared to WT.

**G-H, G)** Confocal microscopy of WT and UBE4B KO (clone H9) RPE-1 cells, serum starved for 24 hours followed by fixation and staining for the ciliary membrane marker ARL13B (green) and centrosomal marker CEP350 (red). Representative confocal images are shown. Scale bars, 10 μm. **H)** Graph showing quantification of cilium length between WT and UBE4B KO cells from n=2 independent biological replicates. Statistical significance was determined by unpaired t test.

**I)** Immunoblot analysis of UBE4B-SD40-RPE-1 clones B7 (top) and E12 (bottom) following treatment with PT-179 for 1 h or 3 h to induce acute degradation of UBE4B. DMSO-treated cells (3 h) were used as controls. mcherry expression is shown as a control for tagged protein expression.

**J-L, J)** Schematic representation of experimental workflow. **K)** Confocal microscopy of UBE4B-SD40-RPE-1 clone E12, serum starved for 24 hours prior to treatment with DMSO or PT-179 to induce acute degradation of UBE4B. Scale bars, 10 μm. **L)** quantification of ciliary length from n=2 independent biological replicates. Statistical significance was determined by two-way ANOVA.

**M-O, M)** Confocal microscopy of WT and UBE4B KO RPE-1 cells under different time points of (1, 3, or 6 h) of ciliary disassembly. Representative images are shown: acetylated tubulin (green) and CEP350 (red). Scale bars, 10 μm. **N)** Graph quantifies mean cilia length from n= 3 independent biological replicates. **O)** Table showing mean of disassembly rate constant, half-life and $R^2$.

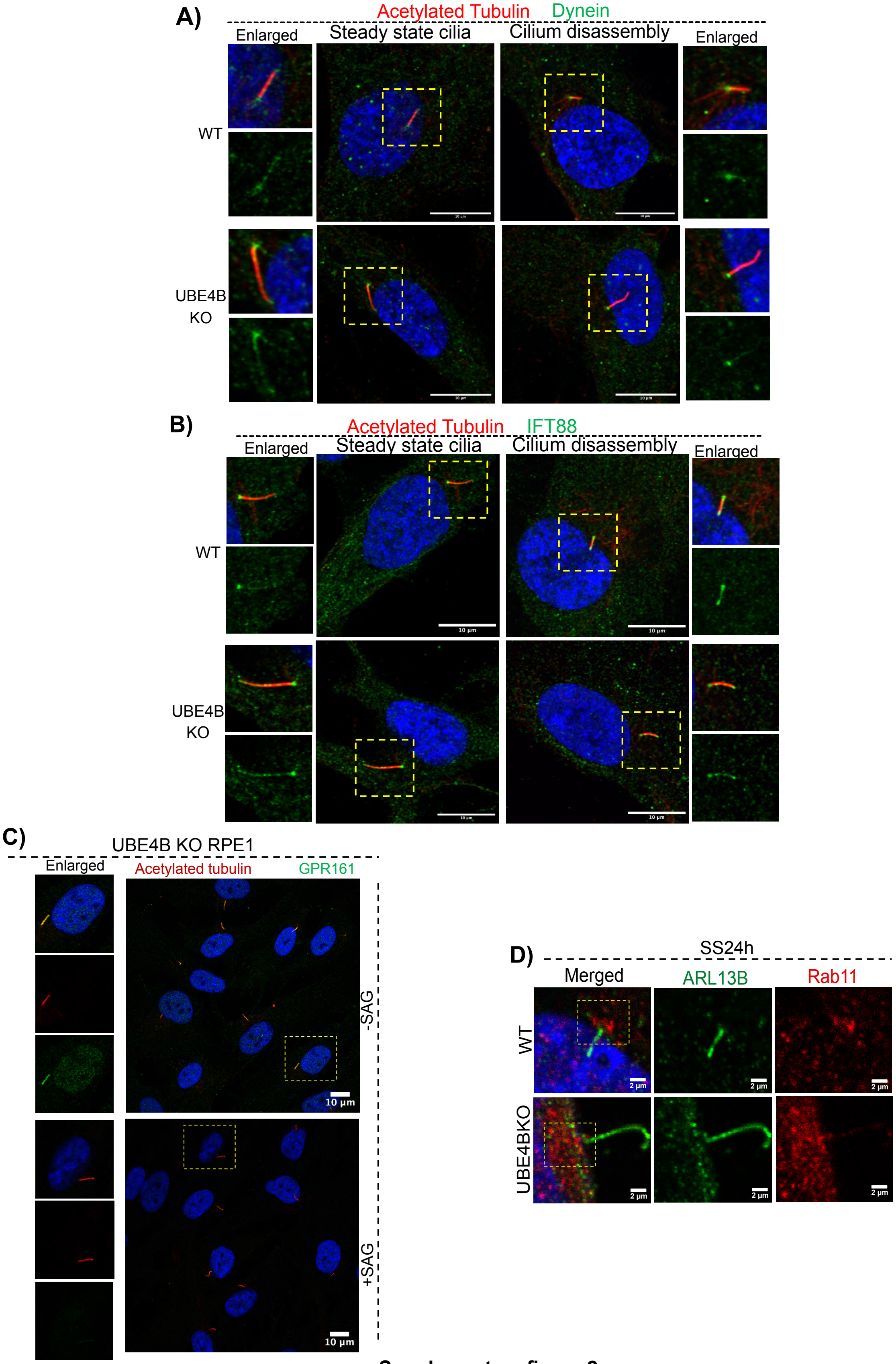


**Supplementary figure 2**

#### Supplementary figure 2

**A-B,** Representative confocal microscopy images showing staining for **(A)** acetylated tubulin and dynein, and **(B)** acetylated tubulin and IFT88 under steady-state (SS24h) and cilium disassembly conditions (SS24h+ 3h serum) in WT and UBE4B KO RPE-1 cells. Insets show enlarged views of merged channel and green channel from the yellow box-marked area. Scale bars, 10 µm.

**C)** Representative confocal microscopy images showing GPR161 and acetylated tubulin staining in UBE4B KO RPE-1 cells under cilium disassembly condition (SS24h+3h serum), in presence or absence of SAG. 200 nM SAG treatment was done as long as serum treatment (3 hours). Insets show enlarged views of merged as well as individual channels from the yellow box- marked area. Scale bars, 10 µm.

**D)** Representative confocal microscopy images from WT and UBE4B KO RPE-1 cells, serum-starved for 24 h and stained for ARL13B and Rab11. Scale bars, 2 µm.

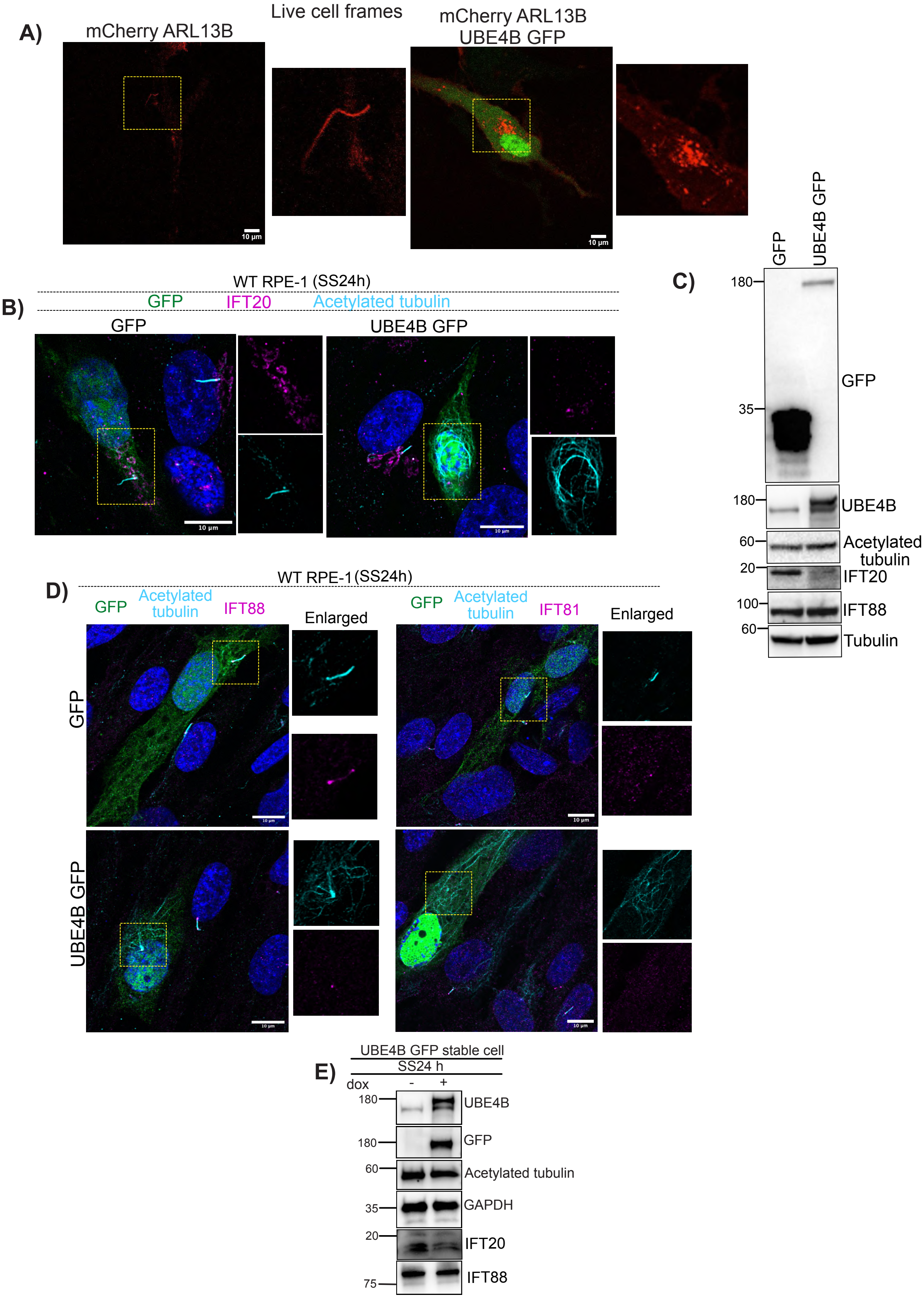


**Supplementary figure 3**

### Supplementary figure 3

**A)** Representative frames from live-cell imaging of WT RPE-1 cells transfected with either mCherry ARL13B alone or with both mCherry ARL13B and UBE4B GFP. Insets show enlarged views of ARL13B from the regions indicated by yellow boxes.

**B-D**, WT RPE-1 cells were transfected with GFP or UBE4B GFP and subsequently serum-starved for 24 h to induce steady-state cilia.

**B)** Representative confocal microscopy images showing IFT20 and acetylated α-tubulin staining. Insets show enlarged views of IFT20 and acetylated tubulin form the yellow box-marked area. Scale bars, 10 μm.

**C)** Immunoblot of cells under the same experimental conditions as in panel B.

**D)** Representative confocal microscopy images showing IFT88, IFT81, and acetylated α-tubulin staining under the same experimental conditions as in panel B. Insets show enlarged views of the regions marked by yellow boxes.

**E)** Immunoblot analysis of UBE4B-GFP-stable RPE-1 cells following 24 h serum starvation and subsequent treatment with vehicle or doxycycline.

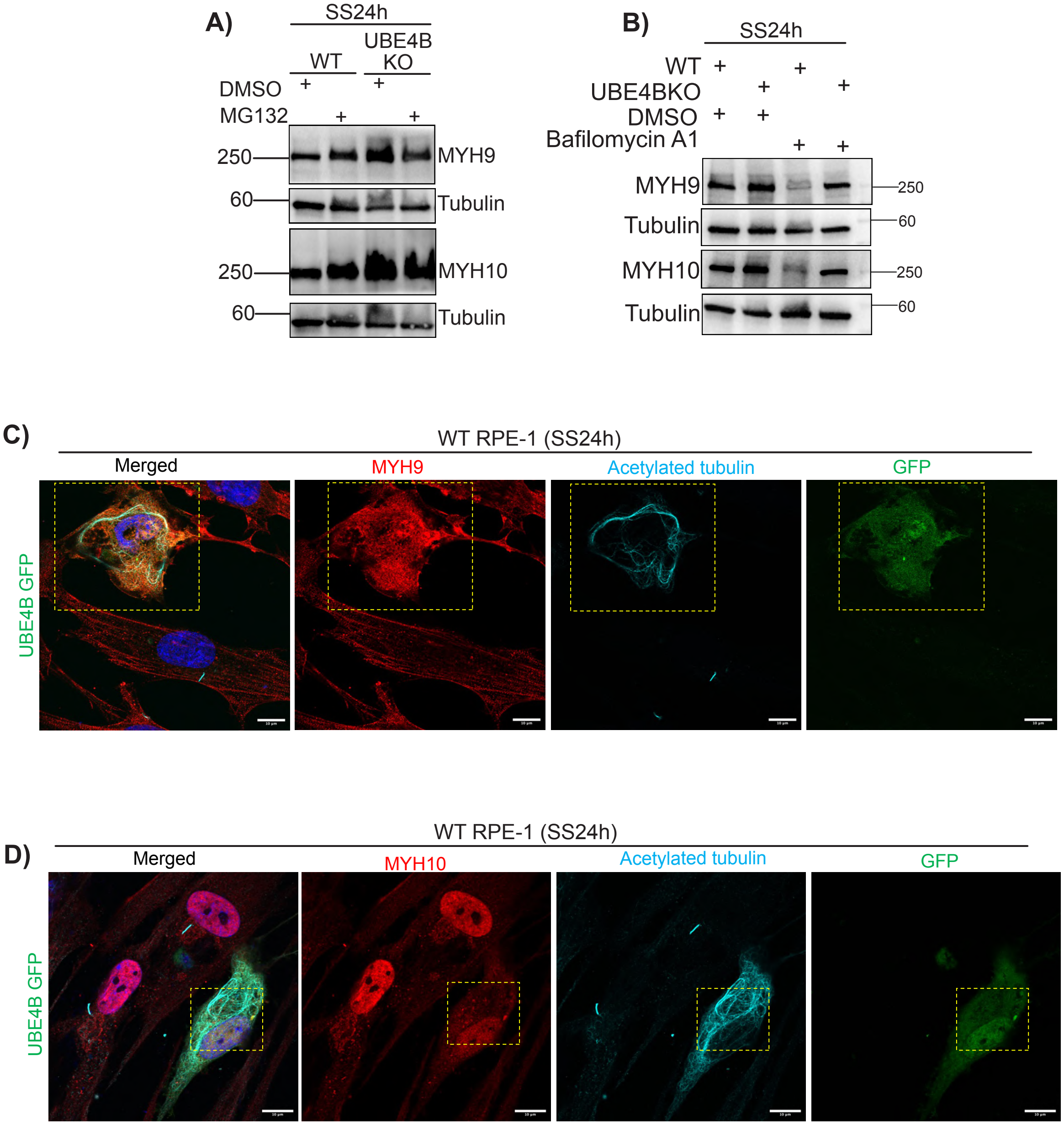


**Supplementary figure 4**

#### Supplementary figure 4

**A-B,** WT and UBE4B KO RPE-1 cells were serum-starved for 24 h. **A)** Immunoblot analysis of cells treated with either DMSO or MG132 (15 μM) during the last 3 h of serum starvation. **B)** Immunoblot analysis of cells treated with either DMSO or bafilomycin A1 throughout the 24 h serum starvation period.

**C-D,** WT RPE-1 cells were transfected with UBE4B-GFP followed by serum starvation for 24 h to induce ciliogenesis.

**C)** Representative confocal microscopy images showing MYH9, acetylated α-tubulin, and GFP.

**D)** Representative confocal microscopy images showing MYH10, acetylated α-tubulin, and GFP.

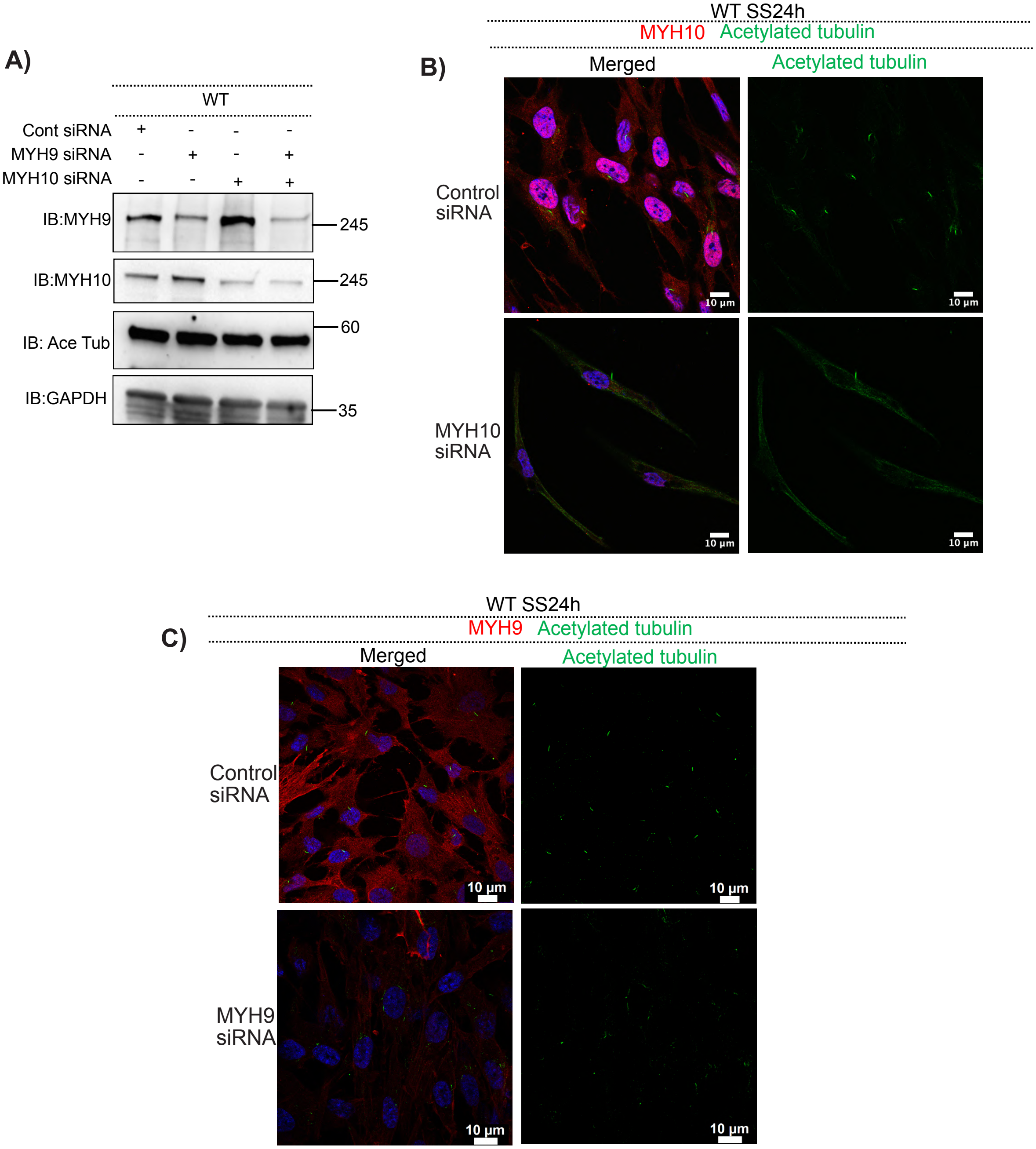


**Supplementary Figure 5**

### Supplementary figure 5

**A)** Immunoblot showing knockdown efficiency in WT RPE-1 cells reverse-transfected with MYH9 siRNA (30 nM), MYH10 siRNA (30 nM), or a combination of both siRNAs (20nM+20nM).

**B)** Representative confocal microscopy images of WT RPE-1 cells reverse-transfected with control siRNA (30 nM) or MYH10 siRNA (30 nM) and serum-starved for 24 h. Cells were stained for MYH10 and acetylated α-tubulin.

**C)** Representative confocal microscopy images of WT RPE-1 cells reverse-transfected with control siRNA (30 nM) or MYH9 siRNA (30 nM) and serum-starved for 24 h. Cells were stained for MYH9 and acetylated α-tubulin.

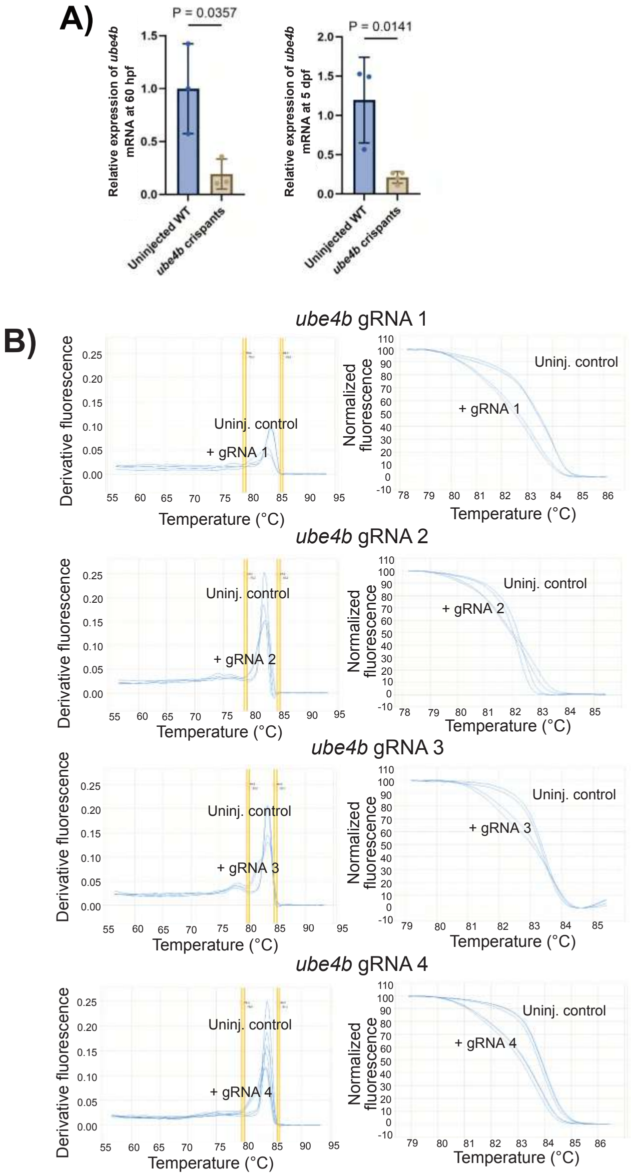


**Supplementary figure 6**

### Supplementary Figure 6

**(A)** qPCRs measuring relative *ube4b* mRNA levels in uninjected WT and *ube4b* crispants at 60 hpf and 5 dpf using *rpl13a* as a housekeeping gene. Each datapoint represents 10 pooled animals: n = 3-4 independent biological replicates. Statistics: unpaired t-test (exact P values indicated).
**(B)** High-resolution melting analysis of uninjected and injected WT embryos to test the gene editing efficiency of each *ube4b* gRNA (gRNAs 1-3: two biological and two technical replicates, gRNA 4: three biological and three technical replicates).

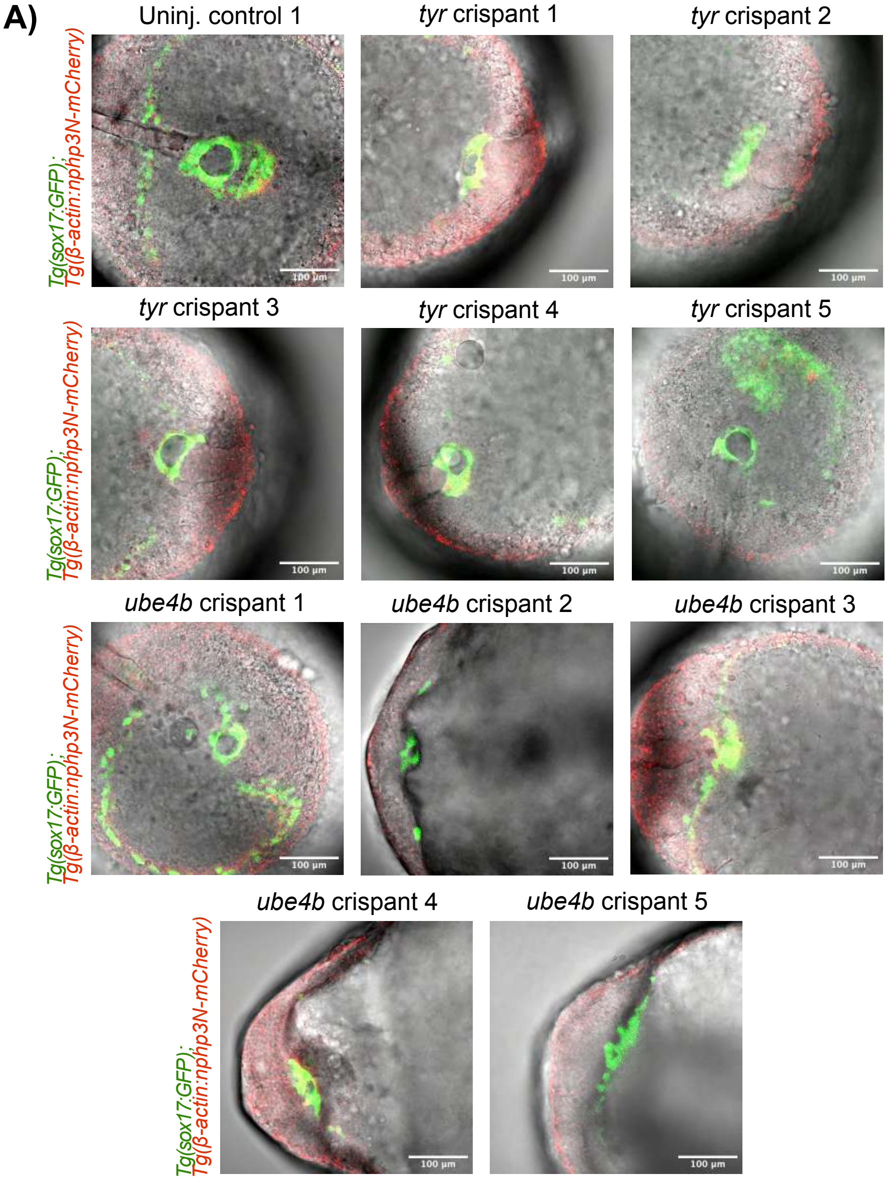


**Supplementary figure 7**

### Supplementary Figure 7

Overviews as maximum intensity projections of Kupffer’s vesicle/dorsal forerunner cells (green, *Tg(sox17:GFP)* at around the 6- somite stage, (~ 14 hpf) in uninjected controls, *tyr* crispants (negative controls) and *ube4b* crispants. Nodal cilia are marked in red (*Tg(β-actin:nphp3N-mCherry)*. Scale bars = 100 μm.
